# Lineage-specific retinoic acid responses link epithelial plasticity at the gastroesophageal junction to Barrett’s esophagus

**DOI:** 10.64898/2026.12.14.773974

**Authors:** Naveen Kumar, Pon Ganish Prakash, Philip Nkemdirim Mbonu, Christian Wentland, Shilpa Mary Kurian, Jaya Bhuvaneshwari Dhanraj, Dajung Son, Hans-Joachim Mollenkopf, Matthias Biebl, Rajendra Kumar Gurumurthy, Cindrilla Chumduri

**Affiliations:** Infection, Carcinogenesis and Regeneration, Molecular and cellular Biotechnology Section, Department of Biological and Chemical Engineering, Aarhus University, Aarhus, Denmark; Department of Molecular Biology, Max Planck Institute for Infection Biology, Berlin, Germany; Department of Microbiology, University of Würzburg, Würzburg, Germany; Department of Surgery, Charite University Medicine Berlin, Germany; Department of General, Visceral, Thoracic and Transplantation Surgery, Ordensklinikum Linz, Linz, Austria

**Author notes:** Corresponding author Email: Cindrilla Chumduri. These authors contributed equally to this work (Naveen Kumar, Pon Ganish Prakash).

## Abstract

Barrett’s esophagus, a precursor of esophageal adenocarcinoma, arises at the gastroesophageal junction, where squamous and glandular epithelia meet. How these lineages respond to shared signals and how those responses relate to metaplasia remain unclear. Spatial transcriptomics of human gastroesophageal tissue spanning healthy, cardia- and intestinal-metaplasia, integrated with single-cell profiles, revealed lineage-partitioned retinoid-associated programs. Gastric glands were enriched for synthesis and handling genes, whereas squamous epithelium expressed receptor, ligand-delivery, and response/feedback components. This distribution changed across metaplastic states. Dietary vitamin A deficiency remodeled the murine squamous-columnar boundary. In lineage-defined organoids, retinoic acid receptor (RAR) activation induced a reversible, low-proliferative, quiescent state in esophageal cells, and retention of lineage. Conversely, RAR inhibition weakened gastric identity and enriched a cell state with intestinal and enteroendocrine features. Reciprocal mapping and genome-wide comparisons linked this gastric state to human intestinalized epithelium. Together, these findings identify distinct roles for retinoid signaling in squamous proliferation and gastric epithelial identity at the gastroesophageal junction and suggest that increased retinoic acid activity drives squamous cells toward quiescence, whereas reduced activity favors a Barrett-associated intestinal program in gastric epithelium.

## Introduction

Barrett’s esophagus (BE) arises at the interface between the stratified squamous epithelium of the esophagus and the glandular epithelium of the stomach and is a recognized precursor of esophageal adenocarcinoma^1^. It is associated with chronic gastroesophageal reflux and is more frequent in men, with prevalence increasing with age and central obesity^2^. Barrett’s epithelium has been described as gastric fundic-, cardia-, or intestinal-type, the latter characterized by goblet cells^1,3^. Its cell of origin remains debated: gastric cardia progenitors, esophageal submucosal gland populations, and a p63⁺KRT5⁺KRT7⁺ transitional basal population at the squamocolumnar junction have each been proposed^4–8^. Human lineage tracing has identified clones spanning transitional basal, squamous, and cardia populations, while Barrett’s epithelium itself is polyclonal^9^. Thus, the boundary comprises closely related populations and is structurally labile. Ancestry alone cannot explain the development of metaplasia, as candidate cell populations are present in many individuals, yet only a subset develop BE. The signals that maintain the distinct identities of these adjacent epithelia, and the consequences of their disruption, are therefore central to understanding the mechanisms underlying metaplastic transformation.

We previously assembled a single-cell atlas of this boundary across embryonic, postnatal, and adult stages, defining its lineage-committed squamous (p63⁺KRT5⁺) and columnar (KRT8-high, GATA6⁺) populations together with the fibroblasts and ligand-receptor networks that connect them^10^. That study provided first evidence that the two epithelia exhibit distinct signalling requirements, with esophageal organoids capable of expanding in the absence of WNT3a and R-spondin, while exposure to these factors compromises their stem cell properties. In contrast, gastric organoids require WNT3a and R-spondin for growth. It is not known whether this is specific to WNT or whether lineage identity also determines the direction of response to other signals.

Retinoic acid (RA), the transcriptionally active metabolite of vitamin A, represents a potential regulatory signal in this context. The esophageal epithelium is responsive to RA, with all-trans retinoic acid (ATRA) inducing glandular morphology and columnar keratin expression in explants and organotypic cultures^11,12^. Furthermore, CYP26A1, an enzyme involved in RA degradation, is upregulated in Barrett-associated adenocarcinoma^13^, while the capacity for RA synthesis from retinol declines with the progression of intestinal metaplasia in human gastric mucosa^14^. Recent work showed that transforming growth factor beta (TGFβ) and bone morphogenetic protein (BMP) together induce a junction-like, KRT7-expressing state in esophageal organoids while p63 is retained^15^. Similarly, our lineage-traced organoids remained within their lineage of origin under WNT conditions that altered growth and differentiation^10^. These findings illustrate that epithelial state can change without lineage conversion; marker expression alone cannot distinguish the two. RA patterns the posterior foregut from which both epithelia derive^16^ and acts through a circuit comprising retinoid uptake and binding, sequential oxidation of retinol to retinaldehyde and RA, retinoic acid receptor (RAR)-retinoid X receptor (RXR)-dependent transcription, and CYP26-mediated catabolism^17–19^. Several components are themselves RA-inducible and participate in feedback regulation^17,19^. Vitamin A supply can be altered by diet. A population-based case-control study linked higher vitamin A intake to lower odds of esophageal adenocarcinoma^20,21^, and a meta-analysis reported an inverse association with esophageal cancer risk overall^22^. Reflux-associated lithocholic acid can also increase retinoid activity in esophageal tissue by competing at the RXR ligand-binding site^11^. Despite the close apposition of the two epithelia, it remains unknown how retinoid-pathway components are organized across the junction, whether the lineages respond differently to increased or decreased RAR activity, and whether either perturbation can induce BE-associated features.

Here we combine spatial transcriptomic profiling of human gastroesophageal tissue spanning the healthy junction, cardia-type, and intestinal metaplasia with and without a residual squamous island, published single-cell cohorts, dietary vitamin-A perturbation in mice, and lineage-traced esophageal and gastric organoids. Our findings reveal a compartmentalized organization of retinoid signaling between the two epithelia, with gastric glands exhibiting the capacity for RA synthesis, whereas the squamous epithelium expresses RA receptors and enzymes involved in RA degradation. In metaplasia, squamous epithelium loses *CYP26B1* and gastric glands lose ALDH1A1, dismantling the partition from both sides. Functional perturbation of RA signaling in each epithelial lineage reveals the distinct consequences of disrupting this regulatory balance. Receptor activation drives the eesophageal epithelium into a reversible quiescent state associated with TGFβ/BMP signalling, while lineage-tracing experiments demonstrate that these cells retain their squamous identity. Receptor inhibition destabilizes gastric identity and induces an intestinal and enteroendocrine state that corresponds transcriptionally to human intestinalized epithelium in both reciprocal and genome-wide comparisons. Consistent with these findings, dietary vitamin A deficiency remodels the gastroesophageal junction (GEJ) in mice, linking reduced retinoid availability to disruption of epithelial homeostasis in vivo. RA signaling therefore maintains this junction through opposite requirements in its two epithelia: excessive RA drives the squamous epithelium into quiescence, while reduced RA drives intestinalization of the gastric epithelium, a key feature of Barrett’s metaplasia.

## Results

### A spatial map of epithelial states across the healthy and metaplastic human gastroesophageal junction

To define which epithelial states are present at the human GEJ and how they change in metaplasia, we performed 10x Visium spatial transcriptomic profiling of four human specimens representing four histological states: healthy GEJ, cardia-type metaplasia (CM), intestinal metaplasia (IM), and intestinal metaplasia containing a residual squamous island (IMe) (Fig. 1a-b). Two serial sections from each specimen were distributed across two Visium slides. After quality control, 17,888 spots were retained across the 17,943-gene human probe panel (Supplementary Fig. 1a).

**Figure 1.**
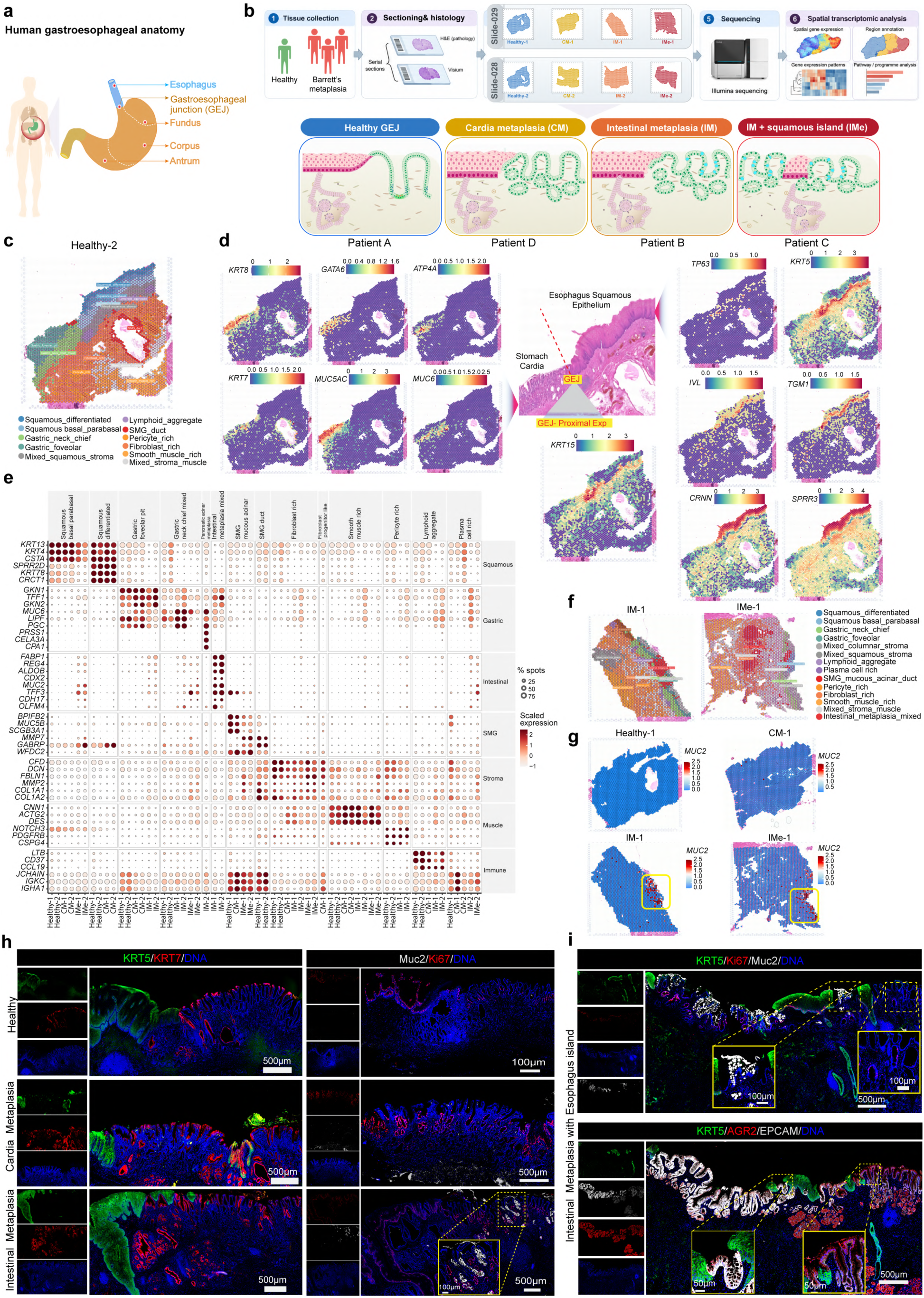
Spatial transcriptomic characterization of epithelial-stromal architecture across the human GEJ and Barrett’s esophagus tissue. **(a)** Schematic of human gastroesophageal anatomy showing the esophagus, GEJ, fundus, corpus, and antrum. **(b)** Workflow for spatial transcriptomic profiling of healthy GEJ, cardia metaplasia (CM), intestinal metaplasia (IM), and IM containing a residual squamous island (IMe). Two serial sections from each patient were distributed across two Visium slides (slide 029: Healthy-1, CM-1, IM-1, and IMe-1; slide 028: Healthy-2, CM-2, IM-2, and IMe-2), followed by sequencing and spatial transcriptomic analysis. The schematic below depicts the major histological features represented by each patient sample. **(c)** Spatial map of annotated spot identities in representative healthy section A2, overlaid on the corresponding hematoxylin and eosin (H&E) image. **(d)** Spatial feature plots showing selected columnar and gastric markers (*KRT8*, *GATA6*, *ATP4A*, *KRT7*, *MUC5AC, and MUC6*) and squamous markers (*TP63*, *KRT5, IVL, TGM1*, *CRNN*, and *SPRR3*) in section A2. The H&E image shows the squamous–columnar boundary, with KRT15 expression highlighting the basal squamous epithelial compartment adjacent to the GEJ. Color indicates normalized expression. **(e)** Dot plot showing marker genes for annotated spot identities across all eight sections. Dot size indicates the percentage of spots expressing each gene; color indicates scaled average expression. Markers are grouped by squamous, gastric, intestinal, submucosal gland (SMG), stromal, smooth muscle, and immune compartments. **(f)** Spatial distribution of epithelial spot identities in representative IM (IM-1) and IMe (IMe-1) sections. **(g)** Spatial expression of *MUC2* in representative healthy (Healthy-1) and metaplastic (CM-1, IM-1, and IMe-1) sections. **(h)** Immunofluorescence images of healthy, cardia-metaplastic, and intestinal-metaplastic human gastroesophageal tissues stained for KRT5 and KRT7 (left) or MUC2 and Ki-67 (right). Nuclei were counterstained with DAPI. **(i)** Representative immunofluorescence images of intestinal-metaplastic tissue containing residual squamous epithelium (IMe), showing KRT5 (green), Ki-67 (red), MUC2 (white), and DNA (blue) (top), and adjacent epithelial territories stained for KRT5 (green), AGR2 (red), EPCAM (white), and DNA (blue) (bottom). Scale bars are indicated in the images. Data in (h) and (i) are representative of n= 3 donor tissue samples.

We annotated spatial transcriptomic spots by integrating canonical lineage markers, cluster-specific differential expression, spatially variable genes, spatial-domain information using BANKSY^23^, and histological context (Supplementary Fig. 1b-d). At the region level, spots were assigned to squamous, junction-squamous, non-intestinal columnar, intestinalized, submucosal gland (SMG), and stromal compartments (Fig. 1c-f, Supplementary Fig. 1c). Higher-resolution annotation resolved finer squamous, gastric, Barrett, and SMG epithelial states, together with surrounding stromal, vascular, and immune compartments (Fig. 1c, f, Supplementary Fig. 1d). Cross-section data integration using Harmony^24^ aligned matching biological identities across specimens and slides rather than by specimen or slide of origin (Supplementary Fig. 1e).

The four tissues differed in epithelial composition. Healthy sections showed stratified squamous epithelium adjacent to gastric/cardia glands (Fig. 1c). Squamous regions expressed basal, parabasal and differentiation markers, including *TP63, KRT5, IVL, TGM1*, *CRNN* and *SPRR3* whereas adjacent gastric regions expressed foveolar, neck, chief and parietal-cell markers, including *KRT8, GATA6*, *ATP4A, GKN1, MUC6,* and *PGC* (Fig. 1d-e). Immunofluorescence confirmed KRT5⁺/p63⁺ squamous epithelium and KRT8⁺ columnar glands (Supplementary Fig. 2a).

CM sections retained predominantly non-intestinal columnar epithelial identities and gastric-associated transcriptional programs, whereas IM sections contained extensive intestinalized epithelial regions characterized by expression of *TFF3, REG4, FABP1, ANPEP, ALDOB* and other intestinal-associated genes (Fig. 1e, f, Supplementary Fig. 2b-c, k). The IMe specimen provided a particularly informative architecture in which residual squamous epithelium was juxtaposed with gastric, mixed gastric-intestinal, and intestinalized epithelial states within the same specimen, allowing these states to be compared without confounding by patient (Fig. 1f). Alcian blue-periodic acid-Schiff staining identified acidic mucin-containing goblet cells only in IM tissue (Supplementary Fig. 2d). MUC2 and CDX2 were largely absent from healthy and CM tissues and enriched in intestinalized regions of the IM and IMe specimens, increasing from squamous through non-intestinal columnar to intestinalized regions in both serial sections (Fig. 1g, Supplementary Fig. 2e-i). Consistent with these individual markers, the broader Barrett-associated intestinal-context signature was enriched in intestinalized territories of the IM and IMe specimens (Supplementary Fig. 2g).

Immunofluorescence further confirmed the major epithelial states represented in the spatial dataset. Healthy tissues displayed KRT5/KRT7-defined squamous and glandular compartments, whereas metaplastic tissues showed expansion of KRT7-positive columnar epithelium and acquisition of MUC2-positive intestinal epithelial features (Fig. 1h). In tissues containing adjacent squamous and metaplastic compartments, KRT5-positive squamous epithelium remained spatially separate from AGR2/EPCAM and MUC2/MUC4-associated glandular epithelial regions (Fig. 1i, Supplementary Fig. 2j). Differential expression analysis within individual patients identified intestinalization-associated genes, including *MUC2*, *SPINK4*, *REG4*, *TFF3*, *FABP1* and *ANPEP*, relative to non-intestinal columnar epithelium in IM and squamous epithelium in IMe, with concordant expression differences across serial sections (Supplementary Fig. 2k, Supplementary Data 1). Together, these analyses establish a spatial map of squamous, gastric, and intestinalized states at the human GEJ, enabling us to test whether retinoid-associated programs change uniformly or in a lineage-dependent manner during metaplasia.

### Retinoid synthesis and receptor response are partitioned by lineage and change across metaplastic states

Because several RA pathway components are themselves RA-inducible, no single gene reports pathway activity^17,19^. We therefore examined three gene modules across epithelial regions in all eight sections: synthesis and handling, RAR/RXR context, and response and feedback (Fig. 2a). Genes associated with RA synthesis and handling showed prominent epithelial-state specificity. *ALDH1A1*, which converts retinaldehyde to RA, and RDH10, which oxidizes retinol to retinaldehyde, were preferentially represented in gastric and glandular epithelial contexts. By contrast, *RARA* and other *RAR/RXR* receptor components were prominent in squamous epithelium (Fig. 2a). The response/feedback genes *DHRS3*, which limits RA synthesis by reducing retinaldehyde back to retinol^25,26^, and *CRABP2*, which facilitates intracellular RA delivery to nuclear receptors^27^, were also enriched in squamous epithelial spots. Intestinalized regions frequently retained synthesis/handling-associated expression while showing lower representation of several canonical response/feedback components. Thus, genes associated with RA production and response showed distinct distributions across epithelial compartments.

**Figure 2.**
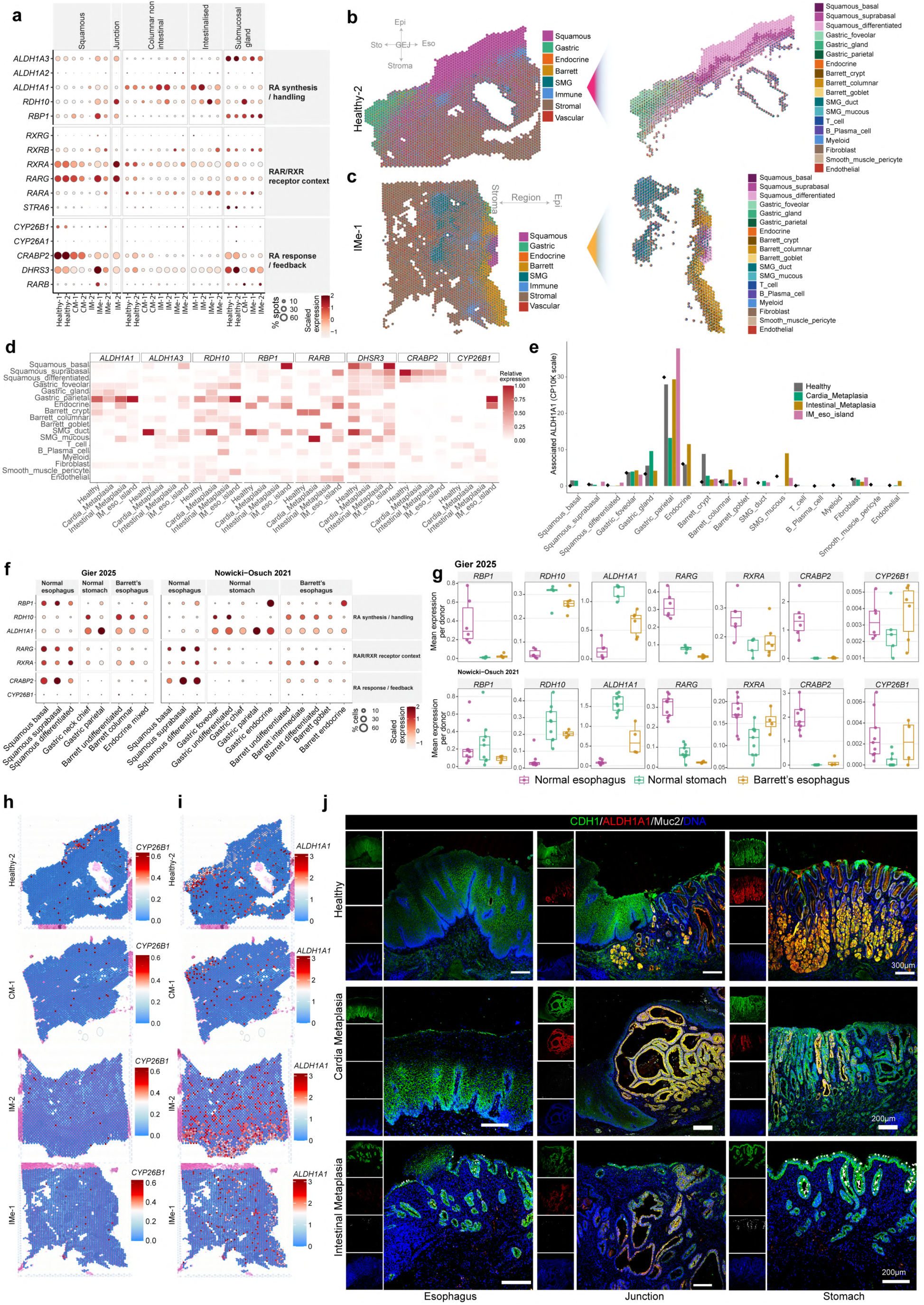
Retinoid pathway gene expression is spatially organized across gastroesophageal epithelial compartments. **(a)** Dot plot showing expression of retinoid pathway genes across epithelial regions in all eight Visium sections. Genes are grouped into RA synthesis/handling, RAR/RXR context, and RA response/feedback modules. Dot size indicates the percentage of spots expressing each gene; color indicates scaled average expression. **(b, c)** Representative maps from RCTD showing inferred broad (left) and fine (right) cell-type composition in healthy and IMe tissues. Broad classes include squamous, gastric, Barrett-associated, endocrine, submucosal gland (SMG), immune, stromal, and vascular compartments; fine classes resolve epithelial and stromal subtypes. **(d)** Heatmap showing cell type-associated expression of selected retinoid pathway genes, estimated by non-negative least-squares regression of Visium expression on RCTD-derived cell-type fractions within each tissue condition. Estimated expression was scaled relative to the maximum value of each gene across cell types and conditions. Blank entries indicate insufficient cell-type representation (summed fractional weight < 20). **(e)** Estimated *ALDH1A1* expression associated with inferred cell types across healthy, CM, IM, and IMe tissues. Bars show tissue-derived cell-type-associated expression estimated by non-negative least-squares regression, expressed as counts per 10,000; black dots show corresponding expression in the single-cell RNA-sequencing (scRNA-seq) reference after gene-specific scaling to the spatial expression units. (**f**) Dot plots of retinoid pathway gene expression across epithelial cell types in the external scRNA-seq reference datasets. Dot size indicates the percentage of cells expressing each gene; color indicates scaled average expression within each dataset. **(g)** Donor-level expression of selected retinoid pathway genes in normal esophagus, normal stomach, and Barrett’s esophagus in the Gier et al.^9^ (top) and Nowicki-Osuch et al.^8^ (bottom) datasets. Each point represents a donor with at least 20 epithelial cells in the indicated tissue context; boxes show the median and interquartile range. (**h**, **i)** Spatial expression of *CYP26B1* (**h**) and *ALDH1A1* (**i**) in representative Healthy-2, CM-1, IM-2, and IMe-1 sections. Color indicates normalized expression. **(j)** Representative immunofluorescence images of healthy, cardia-metaplastic, and intestinal-metaplastic human gastroesophageal tissues stained for CDH1 (green), ALDH1A1 (red), MUC2 (white), and DNA (blue), across esophageal, junctional, and gastric regions. Intestinalized epithelial regions show reduced ALDH1A1 staining in MUC2-positive areas. Scale bars are indicated in the images. Data in (j) is representative of n= 3 donor tissue samples.

Because each Visium spot contains multiple cells, we next resolved the cellular composition underlying these spatial signals. We deconvolved every spot using robust cell-type decomposition (RCTD)^28^ with published single-cell RNA sequencing (scRNA-seq) data from normal esophagus, cardia, squamocolumnar junction, Barrett’s esophagus, and submucosal glands (SMGs)^8^. Deconvolution resolved squamous, gastric, Barrett-associated, endocrine, SMG, stromal, immune, and vascular populations in their expected locations (Fig. 2b-c, Supplementary Fig. 3a-c). Healthy squamous and non-intestinal columnar regions were dominated by their corresponding inferred lineages, whereas intestinalized regions in the IM and IMe specimens showed increased Barrett-associated contributions, including crypt and goblet fractions (Supplementary Fig. 3d-e). These assignments were reproducible across serial sections and resolved finer epithelial subtypes, including squamous differentiation states, gastric neck, chief, parietal, and pit cells, as well as mixed epithelial contributions within individual spots (Fig. 2b-c, Supplementary Fig. 3c). We then modeled Visium expression as a function of the RCTD cell-type fractions to estimate cell-type-associated expression in situ*. ALDH1A1* was most strongly associated with gastric epithelial contexts, particularly parietal-like profiles and glands, whereas *CRABP2* and *DHRS3* were associated with squamous basal, parabasal and differentiated cells. *ALDH1A3* localized to SMG ducts, and *RBP1* to squamous basal and SMG cells (Fig. 2d, Supplementary Data 2). Barrett columnar and crypt cells carried comparatively little *ALDH1A1* (Fig. 2d-e, Supplementary Data 2).

To validate these assignments at single-cell resolution, we examined two independent scRNA-seq cohorts^8,9^ comprising 76 samples from 26 donors spanning healthy junction, metaplastic, and Barrett tissue. Both cohorts showed concordant profiles (Supplementary Fig. 4a-e): *ALDH1A1* was highest in gastric parietal cells and lower in Barrett cell types, whereas *RARG, RXRA, RXRB, CRABP2* and *DHRS3* were enriched across squamous layers (Fig. 2f, Supplementary Fig. 4f-h). *ALDH1A3* expression in fibroblasts and SMG duct cells reproduced the Visium assignment (Supplementary Fig. 4h). Donor-level comparisons supported this pattern, with *RBP1, RARG*, and *CRABP2* higher in normal esophagus; *ALDH1A1* and *RDH10* higher in normal stomach; and intermediate *ALDH1A1* in Barrett tissue (Fig. 2g, Supplementary Fig. 4i). Spatial mapping of *CYP26B1* and *ALDH1A1* within representative sections further illustrated this compartmentalization (Fig. 2h-i). *CYP26B1*, which encodes an enzyme that catabolizes RA, was localized to squamous epithelial regions, particularly the basal and parabasal compartments, with reduced expression in the sampled metaplastic squamous regions (Fig. 2h). *ALDH1A1* expression was concentrated in gastric and glandular territories, including residual gastric glands within intestinal-metaplastic tissue, but was less prominent in intestinalized epithelial regions (Fig. 2i).

Immunofluorescence in independent human tissues supported the spatial pattern at the protein level. ALDH1A1 was low in stratified squamous epithelium, prominent in adjacent CDH1-positive gastric/cardial glands, and detectable in non-intestinal columnar metaplasia; staining was weaker and more heterogeneous in MUC2-positive intestinalized regions (Fig. 2j). This contrast was particularly clear where gastric/cardial and intestinalized glands were adjacent within the same specimen.

Together, these spatial and single-cell analyses indicate that retinoid-associated programs are organized differently across epithelial lineages at the human GEJ and are reshaped in metaplastic tissue. This compartmental organization suggests that neighboring epithelia may differ in their capacity for retinoid metabolism and responsiveness to retinoid signaling.

### Vitamin A deficiency remodels both epithelia of the mouse GEJ without lineage replacement

To test whether vitamin A availability contributes to maintenance of GEJ organization, mice were maintained from birth on control, high-vitamin A (Vit-A++) or vitamin A-deficient (Vit-A-) diets and analyzed at 14-20 weeks of age (Fig. 3a). The squamous-glandular interface remained comparatively ordered in control and high-vitamin-A tissues. By contrast, vitamin-A-deficient mice showed recurrent junctional remodeling, including thickening and folding of the squamous epithelium and altered positioning of adjacent glands (Fig. 3b).

**Figure 3.**
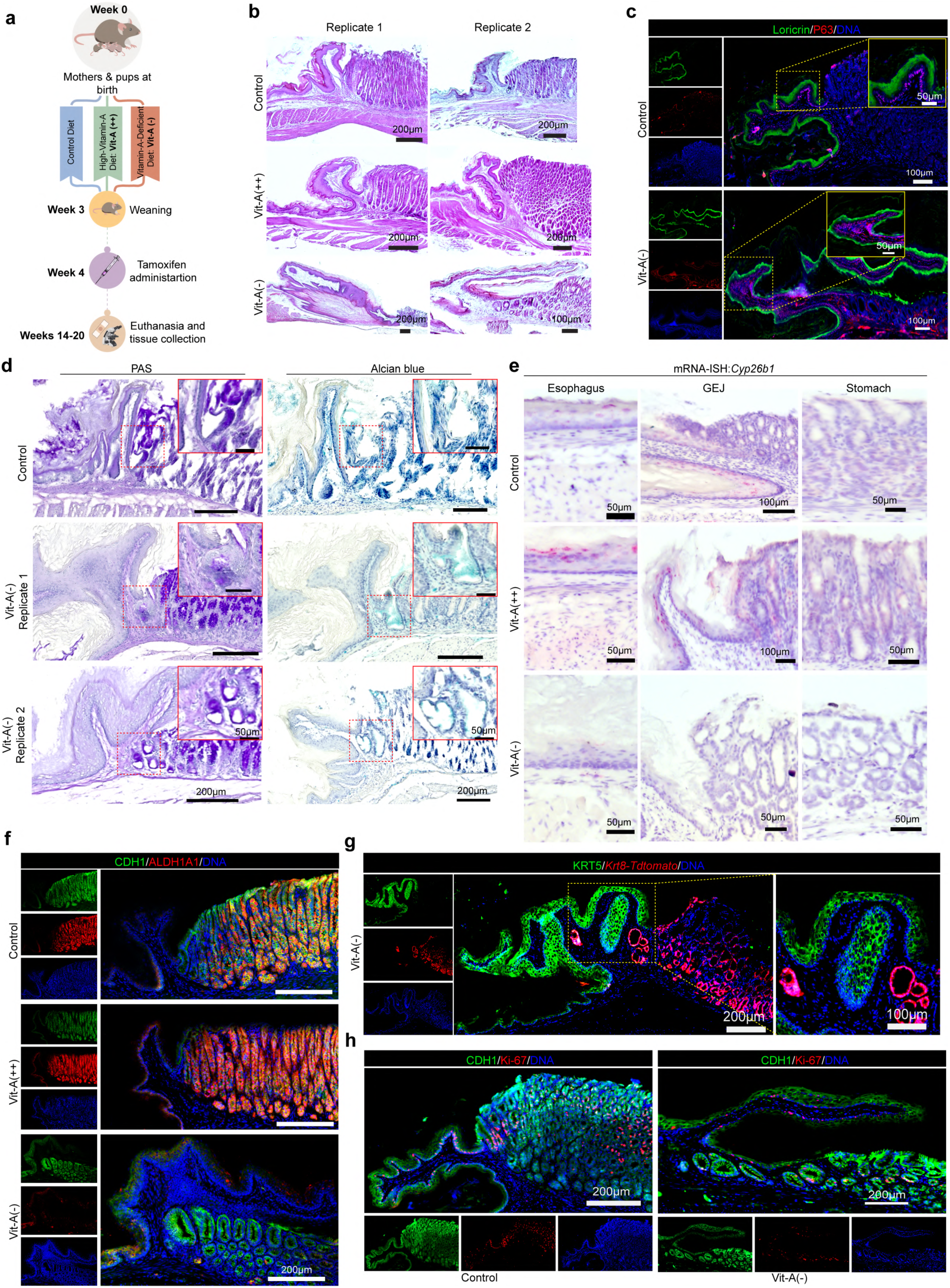
Dietary vitamin A deficiency remodels epithelial organization and retinoid-associated gene expression at the murine squamocolumnar junction. **(a)** Experimental design for dietary vitamin A modulation in mice. Animals received control, high-vitamin-A (Vit-A++) or vitamin-A-deficient (Vit-A-) diets from birth, were weaned at 3 weeks, received tamoxifen administration at 4 weeks, and were analyzed at 14–20 weeks. **(b)** Representative hematoxylin and eosin (H&E)-stained sections of the squamocolumnar junction from control, Vit-A++, and Vit-A- mice; two independent replicates are shown. **(c)** Immunofluorescence images of control and Vit-A- tissues stained for loricrin (green), p63 (red), and DNA (blue). Insets show higher-magnification views. **(d)** Periodic acid–Schiff (left) and Alcian blue (right) staining of junctional tissues from control and Vit-A- mice, showing mucin-associated changes in the glandular compartment. Two Vit-A- replicates are shown; boxed regions are enlarged. (e) *Cyp26b1* mRNA in situ hybridization across esophageal, GEJ, and gastric regions in control, Vit-A++, and Vit-A- mice. Red indicates the *Cyp26b1* signal; DNA is shown in blue. **(f)** Immunofluorescence images showing CDH1 (green), ALDH1A1 (red), and DNA (blue) in the GEJ epithelium of control, Vit-A++, and Vit-A- mice. **(g)** Lineage tracing in *Krt8-CreERT2;Rosa26-tdTomato* mice under vitamin-A-deficient conditions, showing KRT5 (green), Krt8-lineage-labeled cells (red), and DNA (blue) at the squamocolumnar junction. **(h)** Immunofluorescence images showing CDH1 (green), Ki-67 (red), and DNA (blue) in control and Vit-A- GEJ tissues. Scale bars are shown in the images. Data in (b-g) are representative of n= 3 independent biological mice tissue samples.

In control tissue, p63-positive cells were largely confined to basal layers, whereas loricrin marked differentiated superficial squamous cells (Fig. 3c). Vitamin A deficiency expanded the p63-positive compartment into multiple basal and parabasal layers, while loricrin-positive cells remained, indicating remodeling of the squamous epithelial hierarchy without loss of squamous identity. Glands containing both acidic and neutral mucins were evident at the remodeled boundary in Vit-A- diet mice (Fig. 3d); however, mature goblet cells were consistently absent across all conditions, indicating that these changes did not represent bona fide intestinal metaplasia.

We next examined retinoid-associated markers in the remodeled junction. *Cyp26b1*, a mouse gene encoding an RA-responsive feedback component, was detected mainly in esophageal and junctional epithelium by single-molecule RNA in situ hybridization; its signal was strongest in Vit-A++ mice, weaker in controls, and nearly absent in Vit-A- mice (Fig. 3e). ALDH1A1, a mouse enzyme associated with retinoid synthesis, was abundant in gastric epithelium of control and Vit-A++ mice but reduced in Vit-A- mice (Fig. 3f). These expression changes accompanied vitamin-A-deficiency-induced remodeling and paralleled the reduced ALDH1A1 signal observed in human metaplastic gastric epithelium.

To determine whether junctional remodeling involved contribution from the glandular lineage, we traced Krt8-expressing epithelial cells using *Krt8-CreERT2;Rosa26-tdTomato* mice. Under vitamin A-deficient conditions, Krt8-lineage-labeled glandular structures extended toward the remodeled junction but labeled cells did not acquire KRT5 expression or populate the expanded KRT5-positive squamous compartment (Fig. 3g). Analysis of proliferative activity further supported broad epithelial remodeling. Ki-67-positive cells were detected within glandular and junctional epithelial compartments under both control and vitamin A-deficient conditions, but their spatial distribution differed within the remodeled junctional epithelium of vitamin A-deficient mice, matching the expanded p63-positive compartment and altered architecture of CDH1-positive epithelium (Fig. 3h, Supplementary Fig. 4j). Together, sustained vitamin A deficiency remodeled the squamous-columnar boundary, expanded the p63⁺ basal/parabasal squamous compartment, and altered retinoid-associated features in adjacent gastric epithelium without causing lineage replacement.

### Esophageal and gastric organoids show lineage-specific responses to RAR perturbation

To compare retinoid responses between epithelial lineages, we established lineage-traced organoids from esophageal squamous epithelium (*Krt5-CreERT2;Rosa26-tdTomato*) and gastric glands (*Krt8-CreERT2;Rosa26-tdTomato*)^29,30^. We treated them with ATRA, which activates RAR signaling, or the pan-RAR inverse agonist BMS493, which suppresses it below untreated levels^31,32^ (Fig. 4a-b). Esophageal organoids retained stratified KRT5/p63-positive architecture, whereas gastric organoids showed a simple KRT8-positive glandular morphology (Fig. 4a).

**Figure 4.**
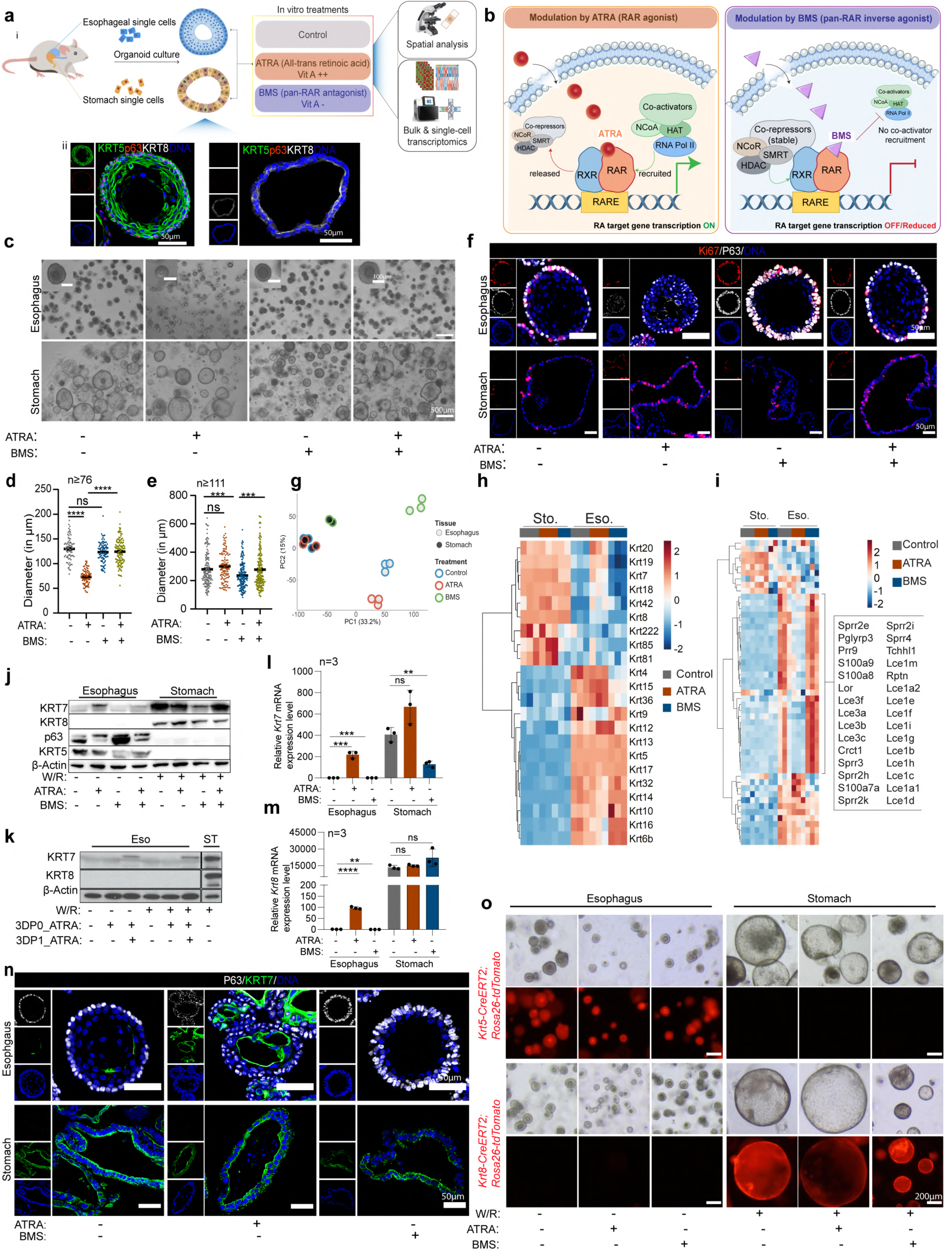
RA receptor perturbation elicits distinct responses in esophageal and gastric organoids **(a)** (i) Schematic of the three-dimensional (3D) organoid workflow. Single cells isolated from mouse esophageal and gastric epithelia were cultured as organoids and treated with vehicle (control), ATRA, or the pan-retinoic acid receptor (RAR) inverse agonist BMS493, followed by imaging, microarray, and single-cell transcriptomic analyses. (ii) Representative immunofluorescence images showing esophageal (left) and gastric (right) organoid architecture stained for KRT5 (green), p63 (red), KRT8 (white), and DNA (blue). **(b)** Schematic of retinoic acid receptor (RAR)/retinoid X receptor (RXR) transcriptional activity. ATRA promotes coactivator recruitment at RA response elements (RAREs), whereas BMS493 favors a repressive receptor complex. **(c)** Representative bright-field images of esophageal and gastric organoids treated with ATRA, BMS493, or both. **(d, e)** Quantification of esophageal (**d**) and gastric (**e**) organoid diameter after ATRA and/or BMS493 treatment. Each dot represents one organoid. *n* represents the number of organoids quantified. **(f)** Immunofluorescence images of esophageal and gastric organoids stained for Ki-67 (red), p63 (white), and DNA (blue) after the indicated treatments. **(g)** Principal component analysis of bulk transcriptomic profiles from control-, ATRA-, and BMS493-treated esophageal and gastric organoids. **(h, i)** Heatmaps showing treatment-associated expression of epithelial keratin genes **(h)** and stratified squamous differentiation and cornified envelope genes (**i**). ATRA increased simple epithelial keratin expression and reduced differentiation-gene expression in esophageal organoids. Color indicates row-scaled expression. **(j)** Western blot analysis of KRT7, KRT8, p63, and KRT5 in esophageal and gastric organoids under the indicated WNT/R-spondin (W/R) and treatment conditions; β-actin was the loading control. **(k)** Western blot analysis of KRT7 and KRT8 in esophageal organoids after the indicated ATRA treatment and withdrawal/recovery conditions. Gastric organoid lysate was included as a positive control. (**l, m**) Quantitative reverse-transcription PCR (qRT-PCR) analysis of mouse *Krt7 (***l**) and *Krt8* (**m**) mRNA in esophageal and gastric organoids after ATRA or BMS493 treatment. **(n)** Representative immunofluorescence images of control-, ATRA-, and BMS493-treated esophageal and gastric organoids stained for p63 (white), KRT7 (green), and DNA (blue). **(o)** Representative bright-field and tdTomato fluorescence images of organoids derived from mouse *Krt5-CreERT2;Rosa26-tdTomato* and *Krt8-CreERT2;Rosa26-tdTomato* epithelium under the indicated W/R and treatment conditions. Nuclei were counterstained with DAPI in (a), (f), and (n). Scale bars are shown in the images. Data and images are representatives of three independent biological replicates, data in (o) is from representative of two independent biological replicates. Data in (d), (e), (l), and (m) are mean ± SEM; ns, not significant; **P < 0.01, ***P < 0.001, ****P < 0.0001. Statistical significance was determined using a two-tailed Student’s *t*-test. Source data are provided as a Source Data file.

ATRA treatment strongly restricted esophageal organoid growth but had comparatively little effect on gastric organoid diameter (Fig. 4c-e, Supplementary Fig. 5a-c). In esophageal organoids, BMS493 alone had little effect on overall growth and counteracted ATRA-induced growth restriction. In gastric organoids, BMS493 reduced size, an effect attenuated by ATRA co-treatment (Fig. 4c-e). Serial passaging showed that ATRA impaired esophageal organoid propagation, whereas BMS493 alone had little effect; gastric organoids propagated under all conditions (Supplementary Fig. 5d).

Consistent with these growth effects, ATRA reduced Ki-67-positive cells in esophageal organoids, whereas BMS493-treated cultures retained a prominent p63-positive proliferative compartment, resembling the expansion observed in vitamin-A-deficient mouse tissue (Fig. 4f). Proliferative activity in gastric organoids was better maintained with ATRA than with RAR inhibition. Microarray profiling clearly distinguished esophageal from gastric epithelial samples. Within the esophageal lineage, samples segregated according to treatment (control, ATRA, or BMS493), whereas gastric control and ATRA samples largely overlapped, with only BMS493-treated samples showing distinct separation (Fig. 4g, Supplementary Fig. 5e-g, Supplementary Data 3-4). In gastric organoids, ATRA altered 1,436 genes relative to control, compared with 4,480 after BMS493, consistent with greater sensitivity to RAR inhibition (Supplementary Fig. 5f).

ATRA also remodeled differentiation programs in esophageal organoids where the expression of simple-epithelial keratins (*Krt7, Krt18, Krt19*, and *Krt20*) increased, whereas stratified squamous genes (*Sprr3*, *Sprr2h*, and *Lor*) decreased (Fig. 4h, i; Supplementary Data 6-7, Supplementary Fig. 5g). Western blotting and quantitative reverse-transcription PCR (qRT-PCR) confirmed strong KRT7 induction, with comparatively little change in KRT8 (Fig. 4j, l-m). KRT7 localized mainly to inner differentiated layers, while p63-positive cells remained present; its induction persisted across tested WNT conditions and reversed after treatment withdrawal (Fig. 4k, n).

ATRA-treated organoids also expressed part of a human Barrett-associated signature^33^, including *Krt7, Krt20, Agr2, Bmp2*, and *Id2* (Supplementary Fig. 5h, Supplementary Data 5). Lineage tracing showed that ATRA-responsive organoids remained derived from Krt5-labeled esophageal epithelium, despite acquiring columnar- and Barrett-associated gene features (Fig. 4o; Supplementary Fig. 5i). Thus, ATRA altered epithelial state without converting the esophageal lineage into a gastric lineage. Together, these findings show that RAR perturbation elicits lineage-specific responses: activation restricts growth and remodels differentiation in esophageal epithelium, whereas gastric organoids are more sensitive to RAR inhibition than to additional ATRA.

### ATRA drives esophageal epithelium into a reversible quiescent state linked to TGFβ/BMP signaling

We next examined the transcriptional response underlying ATRA-induced growth restriction. At baseline, gastric organoids showed stronger enrichment of the KEGG retinol-metabolism program^34^ than esophageal organoids (Fig. 5a). Gene set enrichment analysis^35^ of ATRA- and BMS493-treated esophageal organoids relative to their respective controls revealed contrasting enrichment of transforming growth factor beta (TGFβ), retinol-metabolism, Notch, p53, ribosomal and translational programs (Supplementary Fig. 6a).

**Figure 5.**
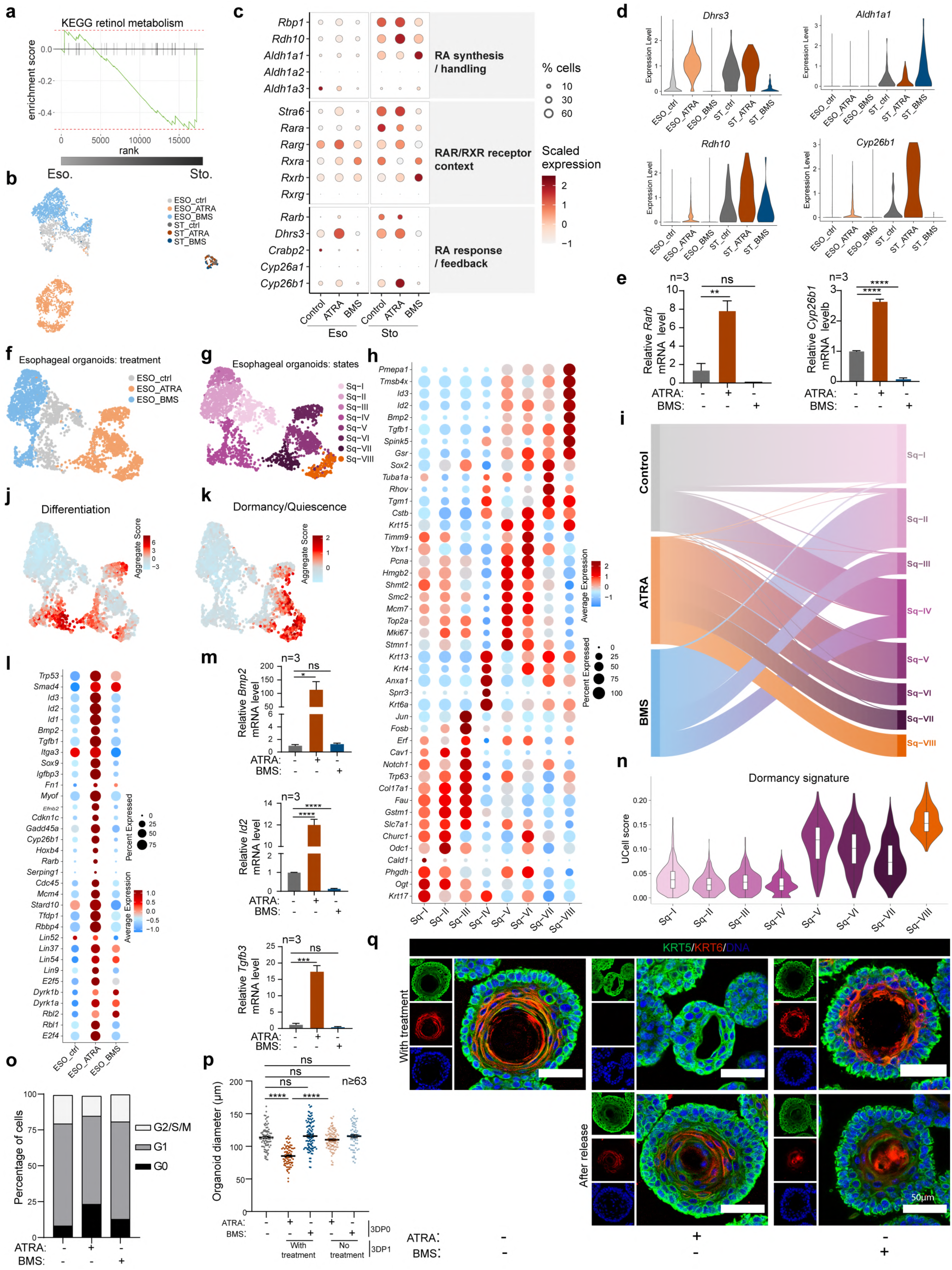
ATRA induces a reversible, quiescence-associated epithelial state in esophageal organoids **(a)** Gene set enrichment analysis (GSEA) showing enrichment of the KEGG retinol-metabolism pathway in esophageal versus gastric organoids. **(b)** Uniform manifold approximation and projection (UMAP) of esophageal and gastric organoid cells across treatment conditions. Each point represents one cell and is colored by tissue of origin and treatment (ESO_ctrl, ESO_ATRA, ESO_BMS, ST_ctrl, ST_ATRA, ST_BMS). **(c)** Dot plot of retinoid-pathway gene expression in control-, ATRA-, and BMS493-treated esophageal and gastric organoids. Genes are grouped into RA synthesis/handling, retinoic acid receptor (RAR)/retinoid X receptor (RXR) context, and RA response/feedback modules. Dot size indicates the percentage of cells expressing each gene; color indicates scaled average expression. **(d)** Violin plots of selected retinoid-pathway genes (*Dhrs3, Aldh1a1, Rdh10,* and *Cyp26b1*) across organoid lineages and treatments. (**e**) Quantitative reverse-transcription PCR (qRT-PCR) analysis of *Rarb* and *Cyp26b1* expression in control-, ATRA-, and BMS493-treated esophageal organoids. **(f)** UMAP of esophageal organoid cells colored by treatment. **(g)** UMAP projections showing esophageal squamous subclusters (Sq-I–Sq-VIII). (**h**) Dot plot of squamous marker-gene expression across subclusters. Dot size indicates the percentage of cells expressing each gene; color indicates scaled average expression. **(i)** Sankey plots showing the distribution of control-, ATRA-, and BMS493-treated esophageal cells across subclusters. (**j, k**) Feature plots of aggregate differentiation (**J**; *Krt13*, *Krt6a*, *Krt4*, *Anxa1*, *Ecm1*, *Cnfn*, and *Cstb*) and dormancy/quiescence (**k**; 34 genes spanning DREAM-complex, quiescence, RA-response, and TGFβ/BMP components; genes listed in l) module scores across esophageal organoid cells. **(l)** Dot plot of dormancy- and quiescence-associated gene expression across control-, ATRA-, and BMS493-treated esophageal organoids. Dot size indicates the percentage of cells expressing each gene; color indicates scaled average expression. **(m)** qRT-PCR analysis of *Bmp2, Id2*, and *Tgfb3* expression after ATRA or BMS493 treatment. **(n)** Violin plots showing UCell scores for the dormancy/quiescence-associated gene signature across esophageal epithelial states. **(o)** Percentage of esophageal organoid cells assigned to G0, G1, and G2/S/M phases across treatments. Data are representative of two independent biological replicates. (**p**) Organoid diameter during continuous treatment (3DP0) and after treatment withdrawal (3DP1). Each point represents one organoid. *n* represents the number of organoids quantified. **(q)** Representative immunofluorescence images of esophageal organoids stained for KRT5 (green), KRT6 (red), and DNA (blue) during continuous treatment (top) and after treatment withdrawal (bottom). Nuclei were counterstained with DAPI. Data and images are representative of three replicates. Scale bars are shown in the images. Data in (e), (m), and (p) are mean ± SEM; ns, not significant; *P < 0.05 **P < 0.01, ***P < 0.001, ****P < 0.0001. Statistical significance was determined using a two-tailed Student’s t-test. Source data are provided as a Source Data file.

Single-cell RNA sequencing (scRNA-seq) separated esophageal from gastric organoid cells (Fig. 5b). In esophageal organoids, ATRA increased canonical RAR-responsive genes, including *Cyp26b1*, *Dhrs3*, and *Rdh10*, whereas BMS493 generally reduced their expression; qRT-PCR confirmed the reciprocal regulation of *Rarb* and *Cyp26b1* (Fig. 5c-e). *Aldh1a1* remained higher in gastric than esophageal organoids across treatments. In gastric organoids, ATRA induced *Rdh10* and *Cyp26b1*, while BMS493 reduced *Dhrs3* (Fig. 5d). Within esophageal organoids, ATRA-treated cells separated from control and BMS493-treated cells (Fig. 5f). Unsupervised clustering resolved eight squamous states (Sq-I–Sq-VIII); control and BMS493 cells were concentrated in Sq-I–Sq-IV, whereas Sq-V–Sq-VIII were composed almost exclusively of ATRA-treated cells (Fig. 5g-i, Supplementary Fig. 6b-d, Supplementary Data 8-9). Thus, ATRA redistributed cells into distinct epithelial states rather than uniformly changing the pre-existing population.

Notably, Sq-VIII showed the strongest expression of RA genes such as *Rdh10, Stra6, Rarg, Dhrs3* (Supplementary Fig. 6e). ATRA-enriched states also expressed TGFβ/BMP-associated genes, including *Tgfb1, Bmp2, Id2,* and *Id3*, together with transcriptional programs associated with reduced proliferation and increased cellular quiescence (Fig. 5h, j-n; Supplementary Fig. 6f). These states had lower differentiation scores and higher dormancy-associated scores. qRT-PCR confirmed induction of the associated genes, while scRNA-seq localized this transcriptional response predominantly to Sq-VIII (Fig. 5l-n). Cell-cycle analysis showed a higher fraction of ATRA-treated esophageal cells in G0 than in control or BMS493 conditions (Fig. 5o), consistent with growth restriction rather than nonspecific loss of viability. After ATRA withdrawal, organoid size recovered toward control levels, and KRT5-positive outer cells and KRT6-positive differentiated structures reappeared (Fig. 5p, q). Together, these data show that ATRA induces a reversible, low-proliferative esophageal state associated with TGFβ/BMP and quiescence-related programs.

### RAR inhibition destabilizes gastric epithelial identity and shifts mouse organoids toward an intestinal and enteroendocrine state

Because gastric organoids were particularly sensitive to BMS493, we examined their response at single-cell resolution. Control and ATRA-treated cells overlapped, whereas BMS493-treated cells were enriched in a distinct population (Fig. 6a). Clustering resolved four gastric epithelial states (Co1-Co4): control cells occupied mainly Co1-Co3, while BMS493 shifted the population toward Co4; ATRA produced an intermediate distribution (Fig. 6b-c; Supplementary Fig. 7a, Supplementary Data 10). Thus, RA inhibition changed the composition of gastric epithelial states.

**Figure 6.**
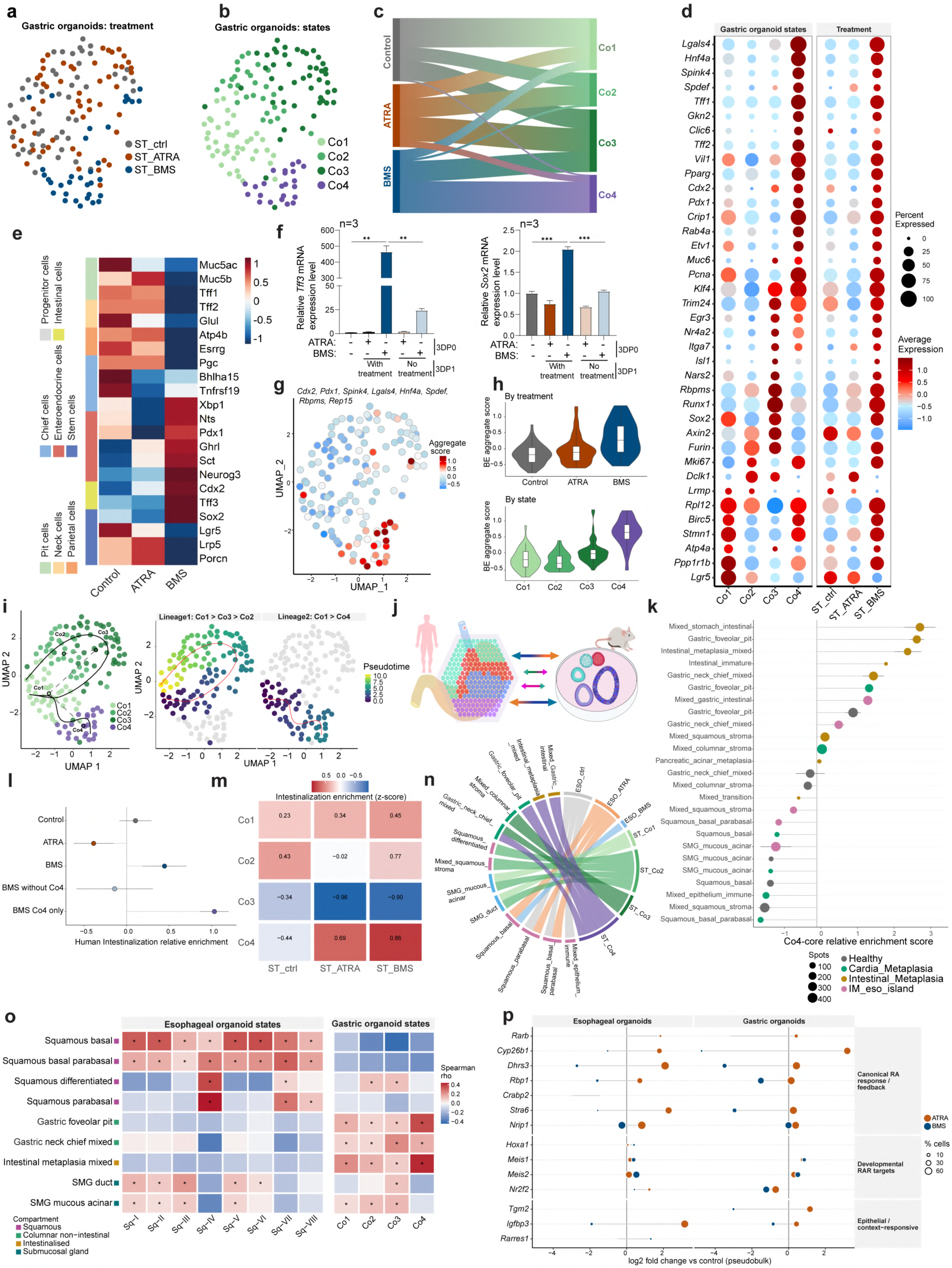
RAR inhibition weakens gastric identity and induces an intestinal/enteroendocrine state that maps to human intestinalized epithelium. **(a)** Uniform manifold approximation and projection (UMAP) of gastric organoid cells colored by treatment. **(b)** UMAP colored by gastric epithelial state (Co1–Co4). **(c)** Sankey plot showing the distribution of control-, ATRA-, and BMS493-treated gastric cells across Co1–Co4. **(d)** Dot plot of marker-gene expression across gastric states (left) and treatment groups (right). Dot size indicates the percentage of cells expressing each gene; color indicates scaled average expression. **(e)** Heatmap of representative gastric-lineage, intestinal/metaplastic, enteroendocrine, and stem/progenitor-associated genes across treatment groups. Color indicates scaled average expression. **(f)** Quantitative reverse-transcription PCR (qRT-PCR) analysis of *Tff3* and *Sox2* expression after continuous treatment (3DP0) and after treatment withdrawal (3DP1). **(g)** UMAP colored by the aggregate Barrett-associated signature score (*Cdx2*, *Pdx1*, *Spink4*, *Lgals4*, *Hnf4a*, *Spdef*, *Rbpms*, and *Rep15*). **(h)** Violin plots of the Barrett-associated score by treatment (top) and gastric epithelial states Co1-Co4 (bottom). **(i)** Pseudotime analysis showing the two inferred trajectories across Co1–Co4 on the UMAP (left) and pseudotime along each inferred lineage (right). **(j)** Schematic of reciprocal cross-species mapping between human Visium epithelial states and mouse organoid states using one-to-one mouse–human orthologs. (**k**) Relative enrichment of the Co4-core transcriptional program across human epithelial states. Points represent the mean scores across serial sections, horizontal bars indicate the range between sections, point size denotes the number of contributing spots, and color indicates tissue condition. **(l)** Relative enrichment of the human intestinalization program across gastric organoid treatment groups, including BMS493-treated cells with Co4 excluded or Co4 considered separately. Points represent mean ± SEM, and n denotes the number of cells per group. **(m)** Heatmap showing enrichment of the human intestinalization-associated gene signature across gastric epithelial states and treatment groups. Values represent mean UCell scores standardized within the gastric organoid lineage. **(n)** Chord diagram illustrating the enrichment of human epithelial-state gene signatures across mouse organoid populations. Mean UCell scores for each human epithelial-state signature were standardized across organoid groups, and links with standardized scores ≥1 are shown. Chord width is proportional to the enrichment score. **(o)** Global cross-species transcriptomic similarity between mouse organoid states and human Visium epithelial identities. Spearman correlations were calculated using gene-wise, standardized group-level expression profiles across 2,354 variable one-to-one mouse–human orthologues. Statistical significance was assessed using a one-sided empirical test based on 1,000 gene-label permutations, followed by Benjamini-Hochberg correction across the correlation matrix; asterisks indicate adjusted P < 0.05. **(p)** Dumbbell plot showing log2 fold changes in group-averaged normalized expression of curated RA-responsive genes in ATRA- and BMS493-treated organoids relative to their lineage-matched controls. Fold changes were calculated using a pseudocount of 0.01. Orange and blue points indicate ATRA and BMS493 treatments, respectively, and point size represents the percentage of cells expressing each gene in the corresponding treatment group. Data in (f) are mean ± SEM; ns, not significant; **P < 0.01, ***P < 0.001. Statistical significance was determined using a two-tailed Student’s t-test. Source data are provided as a Source Data file.

Co4 showed reduced foveolar, mucous-neck, chief, and stem/progenitor programs and increased intestinal and metaplastic programs. Consistent with this shift, BMS493-treated organoids downregulated gastric-identity genes (*Muc5ac, Tff1, Atp4b*, and *Pgc*) and upregulated intestinal and enteroendocrine genes (*Cdx2, Tff3, Hnf4a*, and *Neurog3*). qRT-PCR confirmed induction of *Tff3* and *Sox2,* and removal of treatment following passage reduced the expression and rescued the organoid size (Fig. 6d-f, Supplementary Fig. 7b, Supplementary Data 11). Barrett-associated intestinalization scores were highest in Co4 and BMS493-treated cells (Fig. 6g-h). Trajectory analysis placed Co4 on a distinct branch from Co1-Co3 (Fig. 6i). Co1-Co3 retained stronger canonical RAR-response features, whereas Co4 showed reduced expression of feedback-associated genes, including *Rarb, Cyp26b1* and *Dhrs3* (Supplementary Fig. 7c-e).

We compared the Co4 state with human tissue by mapping its core program, comprising genes that distinguished Co4 from Co1-Co3 both across gastric organoid cells and within BMS493-treated cells, onto the human Visium dataset using one-to-one mouse-human orthologues (Fig. 6j). The relative enrichment score was calculated as the difference between standardized UCell scores^36^ for genes enriched in Co4 and those enriched in Co1-Co3. The Co4-core program showed the highest enrichment in mixed gastric-intestinal, gastric foveolar, and intestinal-metaplasia-associated states, with little enrichment in squamous or submucosal gland states (Fig. 6k; Supplementary Data 12, Supplementary Fig. 7f, Supplementary Data 13).

In the reciprocal analysis, the human intestinalization program showed the highest relative enrichment in Co4, and exclusion of Co4 cells from the BMS493-treated population reduced the overall relative enrichment score (Fig. 6l; Supplementary Data 14, Supplementary Fig. 7g-h, Supplementary Data 15-16). Genes enriched in human intestinalized epithelium showed prominent enrichment in Co4 cells under BMS493 treatment (Fig. 6m; Supplementary Data 17).

Human epithelial-state signature enrichment and genome-wide pseudobulk comparisons supported these relationships, with esophageal organoid states preferentially corresponding to human squamous compartments, while gastric organoid states showed greater correspondence with human gastric and intestinalized compartments (Fig. 6n-o; Supplementary Data 18–19). Within the gastric lineage, Co4 most closely corresponded to human intestinal-metaplasia-associated states, whereas Co1-Co3 aligned with nonintestinal gastric programs (Fig. 6o; Supplementary Fig. 7i, Supplementary Data 19-20).

Finally, canonical RAR-response and feedback genes showed treatment- and lineage-dependent regulation, with prominent induction of *Cyp26b1* under ATRA and reduced expression of several feedback-associated genes under BMS493 (Fig. 6p). Canonical feedback was highest in ATRA-enriched squamous states and lowest in BMS493-enriched Co4. By contrast, developmental and context-responsive genes varied with epithelial state and lineage (Supplementary Fig. 7j-k). These data confirm modulation of canonical RAR output alongside the distinct cell-state responses. Together, RAR inhibition weakened gastric identity and expanded Co4, an intestinal and enteroendocrine state that converged transcriptionally with human intestinalized epithelium. This response contrasts with the ATRA-induced state in esophageal organoids, demonstrating lineage-dependent outcomes of RAR perturbation.

## Discussion

Our study establishes RA signaling as a lineage-dependent regulator of epithelial state at the GEJ. By integrating human spatial and single-cell profiles with dietary perturbation in mice and lineage-traced organoids, we reveal a retinoid program partitioned across neighboring epithelia and altered in metaplasia. Functionally, the same pathway elicits distinct responses according to lineage: increased retinoic acid receptor (RAR) activity induces a reversible, low-proliferative, junction-like state in esophageal squamous epithelium while preserving lineage identity, whereas RAR inhibition weakens gastric identity and expands an intestinal and enteroendocrine state. Reciprocal and genome-wide cross-species mapping links this gastric-derived state to human intestinalized epithelium. These findings advance a state-based model of GEJ plasticity in which retinoid signaling does not act as a uniform boundary cue; instead, each neighboring lineage interprets pathway perturbation differently, with gastric RAR inhibition promoting a Barrett-associated intestinal program in vitro.

The GEJ is a specialized epithelial interface, and several populations have been proposed as contributors to BE, including transitional, gastric cardia and esophageal submucosal gland-associated cells^4–9^. Our findings show that susceptibility to metaplastic change at this labile boundary depends in part on how resident epithelial lineages respond to retinoid signaling. Our previous developmental mapping showed divergence of squamous and columnar trajectories and region-specific epithelial-fibroblast signaling^10^. Building on that framework, we demonstrate that mature squamous and gastric epithelia interpret perturbation of the same retinoid pathway differently.

Human spatial and single-cell analyses revealed a lineage-partitioned organization of retinoid-associated components. Gastric glands were enriched for synthesis- and handling-associated factors, including *ALDH1A1* and *RDH10*, whereas squamous epithelium showed greater expression of *RAR/RXR* components, *CRABP2, DHRS3*, and *RBP1. CRABP2* facilitates RA delivery to nuclear RAR, while *DHRS3* converts retinaldehyde back to retinol and can limit RA synthesis^25–27^. *CYP26B1*, an RA-inducible catabolic component^37^, was likewise localized to squamous epithelium and was reduced in the sampled metaplastic squamous regions. Together, these spatially distinct components suggest that adjacent epithelia are equipped for different aspects of retinoid handling and response.

This organization varied across metaplastic states. ALDH1A1 remained prominent in gastric/cardial glands and non-intestinal columnar metaplasia but was reduced in MUC2-positive intestinalized epithelium. Single-cell data independently supported enrichment of *ALDH1A1* and *RDH10* in gastric populations, while *RARG*, *CRABP2*, and response components were enriched in squamous cells; *ALDH1A3* marked a distinct submucosal-gland-associated compartment. Thus, intestinalization involves selective remodeling of retinoid-associated programs across compartments, rather than a uniform decline in the pathway.

The mouse dietary perturbation extended these observations in vivo. Vitamin A deficiency remodeled the squamous-glandular boundary, expanded the p63-positive basal/parabasal compartment, and altered the position of adjacent glands. It also reduced gastric ALDH1A1 and junctional *Cyp26b1* expression, linking dietary retinoid availability with both tissue architecture and retinoid-associated gene expression. CYP26 enzymes catabolize RA and participate in ligand-induced feedback^37^, placing the *Cyp26b1* change within the broader pathway response.

Retinoid signaling has long been implicated in esophageal epithelial differentiation. Chang et al. showed increased retinoid bioactivity in Barrett tissue and demonstrated that ATRA induces glandular morphology and columnar-associated cytokeratin in human squamous esophageal explants^11^; related effects were later observed in three-dimensional organotypic cultures^12^. These studies established the responsiveness of esophageal squamous epithelium to retinoids, while leaving open whether columnar-marker acquisition reflects lineage conversion. Our developmental mapping placed KRT7 within the broader GE-SCJ context alongside distinct KRT5/P63 squamous and KRT8/GATA6 columnar programs, showing why KRT7 alone cannot define lineage identity^10^. In our organoids, ATRA induced *Krt7, Krt18, Krt19, Krt20*, and additional Barrett-associated genes while reducing stratified squamous programs. p63-positive cells remained, and lineage tracing confirmed that ATRA-responsive organoids retained their Krt5-labeled esophageal origin. These findings establish ATRA-induced epithelial-state plasticity within the squamous lineage, distinct from conversion to a mature columnar lineage.

Single-cell analysis resolved the ATRA response as a distinct RA-responsive state rather than a nonspecific consequence of growth inhibition. ATRA increased canonical feedback genes, including *Rarb, Cyp26b1, Dhrs3, Stra6,* and *Rbp1,* and shifted cells toward squamous states with greater G0 occupancy and quiescence-associated programs. *Dhrs3* induction is consistent with negative feedback that limits further RA production^26,38^. In contrast, developmental RAR-associated genes, including Meis and Hoxa family members, varied with epithelial state and sometimes increased when canonical receptor output was suppressed. This distinction identifies canonical feedback genes as more direct readouts of RAR activity, while developmental targets also reflect lineage state.

The ATRA-induced low-proliferative squamous state was enriched for TGFβ/BMP and quiescence-associated programs, including *Bmp2, Id2, Id3, Tgfb3*, and *Igfbp3*. It also expressed DREAM-complex components that repress cell-cycle genes^39^, while induction of *Id1, Id2,* and *Id3* is consistent with BMP-mediated restraint of differentiation^40^. The phenotype reversed after ATRA withdrawal, demonstrating that growth and stratified organization were recoverable. This response links retinoid signaling to reversible dormancy, as described for hematopoietic stem cells^41^, and to TGFβ/BMP-induced junction-like features in esophageal progenitors^15^. Our findings extend these studies by identifying an RA-responsive, reversible low-proliferative state associated with TGFβ/BMP programs. Direct pathway inhibition will determine whether TGFβ or BMP signaling is required for this response.

In gastric organoids, RAR inhibition enriched Co4, a distinct state with reduced gastric identity and increased intestinal and enteroendocrine features. Co4 also clarifies how retinoid metabolism and receptor output relate to epithelial identity: synthesis- and handling-associated factors persisted despite reduced feedback-gene expression, and ALDH1A1 did not track canonical RAR output; developmental targets such as Meis1 and Meis2 also varied with cell state. This pattern reflects the distinct perturbations used where BMS493 directly inhibits receptor output, whereas dietary vitamin A deficiency limits substrate in intact tissue containing epithelial and stromal compartments. The two interventions therefore engage different parts of the retinoid system while converging on the broader principle that epithelial responses depend on lineage context.

A key strength of our study is the direct comparison of gastric organoid states with the human spatial epithelial landscape. A treatment-controlled Co4 program mapped preferentially to mixed gastric-intestinal, foveolar, and intestinal-metaplasia-associated human states; reciprocally, independently derived human intestinalization programs were most strongly represented in Co4. Genome-wide cross-species comparison across one-to-one orthologs reproduced this correspondence without relying on a curated signature and preserved expected lineage relationships. Esophageal organoid states resembled human squamous compartments, while gastric organoid states resembled gastric and intestinalized compartments. The convergence is therefore supported by complementary signature-based and genome-wide analyses. Co4 is not established as a bona fide Barrett lineage as the organoids were derived from gastric tissue, and BE shares transcriptional programs with other intestinalized gastric states^42^. Rather, RAR inhibition enriches a gastric-derived intestinal/metaplastic state that converges transcriptionally with programs present in human Barrett-associated tissue.

Together, these findings establish lineage-dependent retinoid responses as a mechanism of epithelial-state plasticity at the GEJ. Rather than imposing a uniform boundary signal, retinoid perturbation elicits distinct outcomes in adjacent lineages with a reversible, low-proliferative state in squamous epithelium and an intestinal/enteroendocrine program in gastric organoids that converges with human Barrett-associated states. This state-based framework complements cell-of-origin models by showing how signaling can alter the identity and influence the resident epithelia without requiring direct squamous-to-columnar conversion. In the intact GEJ, these responses likely integrate reflux, inflammation, stromal remodeling, and developmental signals.

## Methods

### Human tissue analysis

Human esophagus, stomach, and GEJ samples were obtained from the Department of Hepatology and Gastroenterology, Charité–Universitätsmedizin Berlin, Germany. The institutional ethics committee approved the study (EA4/034/14), and all participants provided informed consent. Human gastroesophageal tissues containing normal squamous epithelium, cardia-type columnar epithelium, or Barrett-associated intestinal metaplasia were analyzed by H&E, immunofluorescence and RNAscope using the markers listed in the figure legends. ALDH1A1, CDH1, and MUC2 were used to assess gastric/cardial and intestinalized epithelial states. Information on the human samples is provided in Supplementary Data 22.

### Antibodies and chemicals

The following antibodies and chemicals were used: mouse anti-E-cadherin (BD Biosciences, catalog no. 610181); mouse anti-E-cadherin Alexa Fluor 488 (BD Biosciences, catalog no. 560061); rabbit anti-cytokeratin 5–Alexa Fluor 488 (Abcam, ab193894); rabbit anti-cytokeratin 7 (Abcam, ab181598); rabbit anti-cytokeratin 7–Alexa Fluor 555 (Abcam, ab209601); rabbit anti-cytokeratin 8 (Abcam, ab59400); mouse anti-p63 (Abcam, ab375); rabbit anti-Ki-67 (Abcam, ab16667); rat anti-Ki-67–FITC (eBioscience, 11-5698); mouse anti-cytokeratin 6 (Abcam, ab18586); rabbit anti-ALDH1A1 (Abcam, ab52492); anti-MUC2 (Santa Cruz, sc-515032); rabbit anti-loricrin (Abcam, ab85679); rabbit anti-AGR2 (Proteintech, 12275-1-A); mouse anti-MUC4 (Abcam, ab60720); DAPI (Roche, 10236276001); Hoechst (Sigma, B2261); all-trans retinoic acid (ATRA; Sigma, R2625); and the pan-retinoic acid receptor (RAR) inverse agonist BMS493 (Tocris Bioscience, 3509). Secondary antibodies conjugated to Cy2, Cy3, or Cy5 were obtained from Jackson ImmunoResearch Laboratories. Information on antibody dilutions and RRIDs is provided in Supplementary Data 21.

### Mouse experiments and dietary vitamin-A perturbation

All animal procedures were approved by the Landesamt für Gesundheit und Soziales (LaGeSo), Berlin, Germany (G 0026/17), and the relevant institutional authorities at the Max Planck Institute for Infection Biology. Wild-type female C57BL/6 mice, 6–10 weeks old, were obtained from The Jackson Laboratory and used for epithelial cell isolation, organoid culture, and analysis of gastroesophageal tissue. Female C57BL/6 mice carrying *Krt5-CreERT2;Rosa26-tdTomato* or *Krt8-CreERT2;Rosa26-tdTomato* alleles were used for lineage tracing. Mouse strains and Cre induction were described previously^30^. Vitamin A-deficient, control, and high-vitamin-A diets were administered as described previously^30^.

### Organoid culture and maintenance

Esophageal organoids were cultured using our previously established gastroesophageal organoid workflow^29^. Briefly, esophageal tissue was digested with collagenase type II (Calbiochem, 234155), followed by TrypLE (Gibco, 12604021), to isolate epithelial cells. Single cells were passed through a 70-µm cell strainer, washed once with ADF++ medium, resuspended in 50 µL of ice-cold Matrigel (Corning, 356231), and plated in a prewarmed 24-well plate. Organoids were maintained in complete 3D esophageal medium as described previously^29^.

Stomach organoids were cultured using the previously described protocol^29^. Briefly, stomach glands were isolated by treating tissue with 0.5 mM DTT/3 mM EDTA in PBS for 90 minutes at room temperature. Isolated glands were washed once with ADF++, and 100 glands were mixed with 50 µl Matrigel and plated in a prewarmed 24-well plate. After Matrigel polymerization, wells were supplied with complete 3D stomach medium as described previously^29^.

For in vitro lineage tracing, epithelial cells were isolated from C57BL/6 mice carrying either *Krt5-CreERT2;Rosa26-tdTomato* or *Krt8-CreERT2;Rosa26-tdTomato* alleles. 4-Hydroxytamoxifen (4-OHT) was added at a final concentration of 800 nM for 2 days beginning on the first day of culture.

### ATRA and BMS-493 treatment

For treatment experiments, all-trans retinoic acid (ATRA, 1 µM) and BMS493 (2 µM), an inverse agonist of pan-retinoic acid receptors (RARs), were added to organoid cultures from day 0 and maintained for 7–8 days, unless otherwise indicated in the figure legends. Medium was replaced every 3–4 days with fresh 3D medium without ROCK inhibitor. For the passaging ability assay, organoids from all treatment groups were passaged at an equal ratio relative to the control.

For the treatment-withdrawal assay, passage-0 control and treated organoids were dissociated into single cells with TrypLE for 10 minutes (gastric organoids) or 20 minutes (esophageal organoids) at 37 °C in a shaking incubator. A total of 6,000 cells were reseeded in Matrigel and cultured in complete 3D medium with or without ATRA and/or BMS493 at the concentrations indicated in the figure legends.

For FACS analysis, single cells from organoids were fixed with 2% PFA for 20 minutes on ice followed by washing with 0.1% BSA in 1XPBS. Cells were stained with anti-Ki67 antibody and 7AAD, acquired using BD-FACSAria and analyzed using FACSDiva software version 6.1.3.

### Organoid growth and size analysis

Organoid-forming efficiency was calculated as the number of organoids formed relative to the number of cells seeded in Matrigel, as described previously^29^. Organoid diameter was measured using ImageJ.

### Immunofluorescence and microscopy

Immunofluorescence analysis of tissues and organoids followed our previously described gastroesophageal workflow^29^. Samples were fixed in 4% paraformaldehyde (PFA), dehydrated, and embedded in paraffin before staining.

Fluorescence images were acquired using Leica SP5/SP8 confocal microscopes, Keyence BZ-X810 microscope, and an Axio Scan imager. Phase-contrast images were acquired using an Olympus CKX41 inverted microscope. Images were analyzed using ImageJ, Keyence image analysis software, and Zeiss ZEN v3.14.

### H&E, Alcian blue and PAS staining

Paraffin-embedded tissue sections were used for hematoxylin and eosin (H&E), Alcian blue, and periodic acid–Schiff (PAS) staining. H&E staining was performed as described previously^29^. After deparaffinization and rehydration, sections were stained with Alcian blue solution (pH 2.5; Merck, A5268), periodic acid (Merck, 3951), and Schiff reagent (Merck, 3952016), followed by counterstaining with Mayer hematoxylin (Merck, 51275).

### Western blotting

For each treatment, organoids from two wells were pooled, and Matrigel was removed by washing twice with ice-cold phosphate-buffered saline (PBS). The pellet was resuspended in 100 µL 2× Laemmli buffer, heat-denatured, and separated by SDS–PAGE. Proteins were transferred to a polyvinylidene difluoride (PVDF) membrane and blocked for 1 hour in 5% nonfat milk in 1× Tris-buffered saline with Tween 20 (TBST). The membrane was incubated overnight at 4 °C with primary antibody in blocking buffer. After washing, it was incubated for 1 hour with a horseradish peroxidase (HRP)-conjugated secondary antibody and washed again with 1× TBST. Blots were developed using a chemiluminescent reagent and imaged with a gel imager. See Supplementary Fig. 8 for full scan of blots.

### Single-molecule RNA in situ hybridization

Single-molecule RNA in situ hybridization and spatial RNA-protein analysis were performed on paraffin-embedded tissue sections using the previously described gastroesophageal workflow^29^. RNAscope analysis used the RNAscope 2.5 HD Red Reagent Kit and probe from Advanced Cell Diagnostics.

### RT-qPCR analysis

Organoids were separated from Matrigel by washing with ice-cold DPBS, pelleted by centrifugation, and snap-frozen. RNA was isolated using the DNA/RNA Mini Kit (QIAGEN, 80204) according to the manufacturer’s protocol. cDNA was synthesized from 1 µg of RNA by using the RevertAid First Strand cDNA Synthesis Kit (Thermo Fisher Scientific, K1621), reverse transcription was performed in a 20 μl reaction mixture containing 5 μl of 1:20 diluted cDNA, 10 μl Green Master (2x) High Rox (Gernaxxon, M53052.0500), and 1 μM primer. The cycles used were: 10 min at 95 °C, followed by 40 cycles of 15 s at 95 °C and 1 min at 60 °C. The expression level was further analyzed by using the 2^-ΔΔCT^ method after normalization with *Gapdh* gene expression to the individual target gene expression and plotted with GraphPad Prism. The following primers (5’-3’) were used in this study:

Mu-*Krt7*-FW-GGCCTATTCCATCAAGACCA,

Mu-*Krt7*-RV-TTTTTAGCCGATGCAGCTCT;

Mu-*Krt8*-FW-GGCTTCAGCTACGGAATGAG,

Mu-*Krt8*-RV-CGACATCAGAAGACTCGGACA;

Mu-*Rarb*-FW-TGACTGACCTTGTGTTCACCTT,

Mu-*Rarb*-RV-CTTCCAGCAGTGGTTCTTGG;

Mu-*Cyp26b1*-FW-CAAGGGCTGGAGTGTCATGT,

Mu-*Cyp26b1*-RV-TTCAGGAACAGCTTGGCCAA;

Mu-*Bmp2*-FW-AACACCGTGCGCAGCTTCCATC,

Mu-*Bmp2*-RV-CGGAAGATCTGGAGTTCTGCAG;

Mu-*Id2*-FW-TCACCAGAGACCTGGACAGAAC,

Mu-*Id2*-RV-TGCTATCATTCGACATAAGCTCAG;

Mu-*Tgfb3*-FW-AAGCAGCGCTACATAGGTGGCA,

Mu-*Tgfb3*-RV-GGCTGAAAGGTGTGACATGGAC;

Mu-*Tff3*-FW-TCTGGCTAATGCTGTTGGTG,

Mu-*Tff3*-RV-CAGGGCACATTTGGGATACT;

Mu-*Sox2*-FW-ATGGGCTCTGTGGTCAAGTC,

Mu-*Sox2*-RV-GCCGCTCTGGTAGTGCTG;

Mu-*Gapdh*-FW-CATCACTGCCACCCAGAAGACTG,

Mu-*Gapdh*-RV-ATGCCAGTGAGCTTCCCGTTCAG.

### Microarray data processing and analysis

Microarrays were hybridized with RNA from mouse organoid cells cultured in 3D in the presence and absence of ATRA and BMS-493 (n = 3 biological replicates for each treatment). Organoids were washed with ice-cold PBS, pelleted, and resuspended in 1 ml Trizol (Life Technologies); RNA was isolated using the Allprep DNA/RNA Mini Kit (QIAGEN, 80204) according to the manufacturer’s protocol. RNA quantity was measured using a NanoDrop 1000 UV-Vis spectrophotometer (Kisker), and quality was assessed using an Agilent 2100 Bioanalyzer with an RNA Nano 6000 microfluidics kit (Agilent Technologies).

Microarray experiments were performed as single-color hybridizations on an Agilent-028005 SurePrint G3 Mouse GE 8×60K, and Agilent Feature Extraction software was used to obtain probe intensities. The extracted single-color raw data files were background-corrected, quantile-normalized, and further analyzed for differential gene expression using R and the associated BioConductor package LIMMA^43^. For corresponding replicates (condition vs. control in the same animal) we used a paired t-test within animals. Otherwise, an unpaired t-test was used. For each comparison, Genes with a p-Value < 0.05 and an absolute log2 fold change > 1.5 were considered differentially expressed. All statistical analyses were performed with R unless stated otherwise.

We performed a pre-ranked GSEA with 5000 permutations using the associated R package fgsea^44^. For each comparison, probes were converted to Human orthologues and ranked by their t-statistics. Enrichment was computed on Molecular Signature Database (MSigDB)^35^ gene sets from the Hallmark (h.all.v7.0.symbols.gmt), Curated (c2.all.v7.0.symbols.gmt), GO_BP (c5.bp.v7.0.symbols.gmt), regulatory target (c3.all.v7.0.symbols.gmt), oncogenic (c6.all.v7.0.symbols.gmt) and immunologic (c7.all.v7.0.symbols.gmt) category and additional custom gene sets. For further analysis, we computed the false discovery rate (FDR) using the Benjamini-Hochberg method^45^ and considered gene sets with an FDR < 0.05 significantly enriched.

### scRNA-seq sample preparation

Single-cell isolation from control-, ATRA- and BMS493-treated organoids, sample multiplexing, library preparation and sequencing were performed using our established gastroesophageal single-cell workflow^29^.

### 10X Visium spatial transcriptomics sample preparation

Formalin-fixed, paraffin-embedded (FFPE) human tissue samples (in duplicate) were used for spatial transcriptomic analysis using the Visium Spatial Gene Expression Kit (10x Genomics, Cat. No. 1000334). Four 10 µm-thick tissue sections (≥6.5 × 6.5 mm) were used for RNA isolation with the Qiagen RNeasy FFPE Kit. RNA integrity was assessed by DV200 analysis using the Agilent RNA 6000 Pico Kit (Agilent, 5067-1513). Additional 10 µm-thick tissue sections were placed onto Visium Gene Expression slides (10x Genomics, Cat. No. 1000185), followed by hematoxylin and eosin (H&E) staining, human probe hybridization (10x Genomics, Cat. No. 1000364), and library preparation according to the manufacturer’s instructions. Following library quality control, we sequenced on an Illumina NovaSeq 6000 platform using an S1 flow cell (1600M), with 25,000 paired-end reads per tissue-covered spot and a dual-index configuration.

### Bioinformatic analysis of single-cell and 10X Visium spatial transcriptomics

#### Single-cell RNA sequencing data processing and analysis of 3D organoids

Raw sequencing data from control-, ATRA- and BMS493-treated mouse esophageal and gastric organoids were processed using Cell Ranger (v.3.1.0; 10x Genomics)^46^ with the “mkfastq” and “count” pipelines and the mm10 reference genome. MULTI-seq sample barcodes were demultiplexed using deMULTIplex (v.1.0.2)^47^. Cells assigned to more than one barcode were classified as doublets, while unassigned cells were re-evaluated using the “findReclassCells” and “rescueCells” functions. All six conditions were generated, multiplexed, and sequenced in a single experiment; the control esophageal and gastric organoid cells have been described previously^10^ and are analyzed here together with the ATRA- and BMS493-treated cells from the same experiment using the same workflow. We performed downstream analyses in R using Seurat (v.4.4.0)^48^, following our previously established single-cell workflow^10,49^.

Cells with fewer than 100 detected genes, more than 8,500 detected genes, more than 80,000 UMI counts or more than 20% mitochondrial reads were excluded. Cells showing coherent co-expression of squamous and columnar epithelial programs, including *Krt5*/*Krt14*/*Krt6a*/*Krt13* together with *Krt8*/*Krt18*, were additionally removed as mixed or incorrectly assigned transcriptomes. As a result, 2,749 esophageal cells (584 control, 1,062 ATRA-treated, and 1,103 BMS493-treated) and 139 gastric cells (52 control, 53 ATRA-treated, and 34 BMS493-treated) were used for further analyses.

Count data were normalized and variance-stabilized using sctransform (v.0.4.1)^50^, with mitochondrial mapping percentage and cell-cycle scores regressed during normalization. Dimensionality reduction, clustering, and visualization were performed using the “RunPCA”, “FindNeighbors”, “FindClusters” and “RunUMAP” functions on the first 30 principal components. Esophageal and gastric epithelial cells were subsequently reclustered separately to resolve the squamous states Sq-I to Sq-VIII and the gastric states Co1 to Co4, which were annotated using basal, parabasal, differentiated, gastric lineage and intestinal marker genes.

### Differential expression and gene-signature analysis

Cluster marker genes were identified using the Seurat “FindAllMarkers” function with the Wilcoxon rank-sum test, retaining genes detected in at least 15% of cells with a log2 fold-change threshold of 0.25. For state-marker heatmaps, only positively enriched genes with Bonferroni-adjusted P < 0.05 were retained, and the top 15 genes per epithelial state were selected by average log2 fold change.

Gene-signature scoring was performed using the R package UCell (v.2.10.1)^36^ based on the Mann-Whitney U statistic. As UCell is a rank-based scoring method, signature scores are independent of the composition of the dataset. The Barrett-associated epithelial signature comprised *Cdx2*, *Pdx1*, *Spink4*, *Lgals4*, *Hnf4a*, *Spdef*, *Rbpms* and *Rep15*. Differentiation, basal, parabasal, retinoid-response and quiescence-associated signatures were derived from curated gene sets used throughout the analysis. The dormancy-associated signature included genes related to cell-cycle regulation, DREAM-complex activity, quiescence, and RA and TGFβ/BMP responses. The gene sets used for these analyses are provided in Supplementary Data 23.

### Pseudotime analysis

Differentiation trajectories were reconstructed separately for esophageal and gastric organoid cells using Slingshot (v.2.14.0)^51^. The UMAP embeddings and epithelial cell type annotations were used as input, with Sq-I and Co1 specified as the respective starting states. Lineage-specific pseudotime values were calculated using the standard Slingshot workflow and visualized on the corresponding UMAP embeddings.

### Spatial transcriptomics raw-data processing

Raw sequencing data from the eight human gastroesophageal Visium FFPE sections were processed using Space Ranger (v.2.0.1; 10x Genomics) with the “spaceranger count” pipeline. Libraries were processed as Visium V1 FFPE data using the Visium Human Transcriptome Probe Set, which targets 17,943 genes, and the GRCh38-2020-A reference genome. The resulting filtered spot-by-gene matrices and associated image files were used as input for downstream analysis in Seurat.

### Spatial transcriptomics quality control and downstream analysis

Space Ranger outputs from the eight sections were loaded into Seurat (v.4.4) using the “Load10X_Spatial” function. The dataset comprised two serial sections from four patients representing healthy GEJ, cardia metaplasia, intestinal metaplasia, and intestinal metaplasia containing a residual esophageal squamous epithelial island, with each patient contributing one section to each of two Visium slides. Quality-control metrics were assessed independently for each section and inspected in their spatial tissue context. We removed low-quality spots by neglecting barcodes with fewer than 100 detected genes, and did not apply upper count or feature thresholds, since high-count regions corresponded to spatially coherent tissue regions. As an outcome, 17,888 spots were retained for further analyses.

We normalized and variance-stabilized the count data per section using the R package sctransform (v.0.4.1)^52^, retaining the complete probe-panel feature space, followed by principal component analysis using the “RunPCA” function. Each section was then analyzed independently. Dimensionality reduction, clustering and visualization were performed using the “FindNeighbors”, “FindClusters” and “RunUMAP” functions on the top 20 principal components. Cluster marker genes were identified with the “FindAllMarkers” function, retaining positive markers detected in at least 15% of spots with a log fold change of at least 0.25. Spatially variable genes were identified using Moran’s I through the “FindSpatiallyVariableFeatures” function, applied to the top 1000 variable genes. As an independent assessment of spatial organization, spatial domains were detected with the R package BANKSY (v.1.9.5)^23^. Counts were library-size normalized, restricted to the variable genes of the corresponding Seurat object, and embedded using the “runBanksyPCA” function followed by clustering with “clusterBanksy”, with parameters defined as λ = 0.2, k_geom = 6 and clustering resolution 0.8.

### Epithelial spots and cell identity annotation

Spatial transcriptomic spots were annotated by combining canonical lineage markers, cluster-specific DEGs, spatially variable genes, UCell gene-signature scores, BANKSY-derived spatial domains, and the corresponding H&E images. Spots were classified into broad epithelial and nonepithelial compartments and further annotated based on transcriptional features associated with squamous, gastric, intestinal, submucosal gland, stromal, immune, and vascular populations. Mixed identities were retained where spots exhibited transcriptional features of multiple cellular populations. Fine identities resolved the epithelial populations within these compartments, including squamous basal, parabasal and differentiated states, gastric foveolar, neck, chief and parietal states, intestinal immature, enterocyte, goblet and mixed gastric-intestinal states, and submucosal gland duct and mucous acinar states. Identities were assigned independently in each section and required support from the same marker evidence in both serial sections of a patient. Spatial gene-signature scores were calculated using UCell on raw Spatial counts with the maximum rank set to 1,500. Region-level expression and signature summaries were restricted to groups containing at least 10 spots.

### Cross-section integration

For cross-section visualization and assessment of annotation consistency, the eight annotated sections were merged into a single Seurat object and integrated using the R package harmony (v.1.2.3)^24^. Variable features for the merged object were defined as the 3000 integration features selected across sections with the “SelectIntegrationFeatures” function, and principal component analysis was performed on these features with the “RunPCA” function. Batch correction was then applied using the “RunHarmony” function with section as the correction variable, followed by nearest-neighbor graph construction, clustering, and UMAP visualization on the first 30 harmony dimensions. Integrated expression values were used only for visualization and assessment of cross-section alignment.

### Differential expression analysis in human tissue

Differentially expressed genes between spot identities and between epithelial compartments were identified using the “FindAllMarkers” and “FindMarkers” functions. Because each histological condition was represented by one patient with two serial sections, spot-level tests were not treated as independent biological replicates. Comparisons were therefore performed independently on the two Visium slides, and serial-section concordance was used as the reproducibility criterion. Genes were considered concordant when they changed in the same direction in both sections with Bonferroni-adjusted P < 0.05 and an absolute log2 fold change of at least 0.25 in each comparison.

### Processing of external scRNA-seq reference datasets

Two published human gastroesophageal scRNA-seq datasets (Nowicki-Osuch et al. dataset^8^ and Gier et al. dataset^9^) were used for cell-type validation and spatial deconvolution. The Nowicki-Osuch et al. dataset was used as the primary reference for spatial deconvolution and the Gier et al. dataset for independent validation. Nowicki-Osuch^8^ dataset comprised cells from normal esophagus, squamocolumnar junction, stomach, Barrett’s esophagus, and submucosal glands. Duodenal samples were excluded, and the original cell-type, tissue, and donor annotations were retained. Raw UMI counts were reconstructed from the published log-normalized expression matrices using the stored scran size factors and validated by forward reconstruction of the normalized values.

The Gier et al. dataset^9^ was analyzed from raw expression matrices. Genes detected in fewer than 3 cells were removed, and doublets were identified using scDblFinder (v.1.20.2)^53^ with 3,000 features and principal components 1-20. Cells were retained when classified as singlets, contained more than 300 detected genes, and had less than 30% mitochondrial reads; the mitochondrial threshold was increased to 50% for gastric biopsies to retain metabolically active parietal cells. Per-sample high-count outliers were removed at five median absolute deviations above the median log10 UMI count. Samples were normalized individually before merging, and Harmony integration using donor as the correction variable was performed on the first 50 principal components for visualization and annotation. Cell identities were assigned based on canonical markers, cluster-specific genes, and biopsy/donor composition. Dysplastic epithelial states and low-complexity populations were excluded from the reference used for deconvolution.

Cell-type annotations were harmonized across the two references. Transcriptional similarity between annotated cell types was assessed using Pearson correlation of gene-wise standardized mean expression profiles across shared marker genes, comprising up to 15 top-ranked markers per cell type from the primary reference. Donor-level comparisons were restricted to donors contributing at least 20 cells of the relevant type or tissue context.

### Spatial deconvolution and cell type-associated expression

Because each Visium spot contains several cells, the cellular composition of Visium spots was estimated by RCTD using the R package spacexr (v.2.2.1)^28^ with the Nowicki-Osuch et al. dataset^8^. To minimize donor imbalance, the reference was downsampled to a maximum of 300 cells per donor and cell type. Analysis was restricted to genes shared between the reference datasets and the Visium probe panel, excluding mitochondrial genes and genes with insufficient reference-cell detection. RCTD was performed independently for each section in full mode, with a minimum of 100 UMIs per spot and 25 cells per reference cell type. Spots that could not be fitted were excluded from composition-based summaries. One poorly supported submucosal-gland myoepithelial class showing nonspecific localization was excluded. Inferred cell-type fractions were subsequently aggregated into broad squamous, gastric, endocrine, Barrett-associated, submucosal-gland, immune, stromal and vascular lineages. Deconvolution performance was evaluated by spatial localization relative to the annotated compartments and the corresponding histology, and by reproducibility between serial sections.

Cell type-associated expression of selected retinoid pathway genes was estimated using non-negative least-squares regression implemented in the R package NNLM (v0.4.4)^54^, with spot-level expression normalized to counts per 10,000 and RCTD-derived cell-type fractions as predictors. Both serial sections of each tissue condition were pooled for model fitting. Cell types with a summed fractional weight below 20 were excluded from visualization. Estimated expression was compared with the corresponding scRNA-seq reference expression after gene-specific scaling to the spatial expression units.

### Cross-species mapping of organoid and human epithelial states

Mouse and human genes were related through strict one-to-one orthologues obtained with the R package babelgene (v.22.9)^55^. Genes without a unique orthologue, mitochondrial, ribosomal, immunoglobulin and hemoglobin genes, and MALAT1 were excluded. Directional transcriptional signatures were derived from organoid epithelial-state comparisons using an absolute log₂ fold-change threshold of 0.5. For the BMS493-enriched Co4 state, a core signature was defined from genes showing concordant expression differences between Co4 and Co1-Co3 across all gastric organoid cells and within BMS493-treated cells. Up to 100 genes were selected per direction, requiring at least eight genes per gene set for spatial scoring.

Gene signatures were scored in human epithelial spots using UCell, and the resulting scores were standardized across epithelial spots. Relative enrichment scores were calculated as the difference between the standardized enrichment scores of genes upregulated in the epithelial state of interest and genes upregulated in the corresponding reference state. Positive values indicate greater relative enrichment of the epithelial state of interest, whereas negative values indicate greater enrichment of the reference state. For reciprocal mapping, human intestinalization-associated gene signatures were derived from comparisons of intestinalized and nonintestinal columnar epithelium within serial sections of patients B and C. The selected genes were mapped to their one-to-one mouse orthologues and scored in organoid cells using UCell. Enrichment scores were standardized separately within the esophageal and gastric lineages before calculating the relative enrichment score. Organoid groups containing fewer than five cells were not used for biological interpretation. Gene signatures and their corresponding orthologues are provided in Supplementary Data 24.

### Cross-species transcriptomic similarity

Global cross-species transcriptomic similarity was assessed using group-level expression profiles of mouse organoid epithelial states and human spatial epithelial identities across 2,354 variable one-to-one mouse–human orthologues. Mean normalized expression profiles were calculated for each epithelial state and standardized gene-wise within each species. Spearman correlation coefficients were computed between the resulting expression profiles. Statistical significance was assessed using a one-sided empirical test based on 1,000 gene-label permutations, followed by Benjamini-Hochberg correction across each correlation matrix.

### Statistics and reproducibility

Statistical analyses and graphical representations were performed using GraphPad Prism (version 8). Data are presented as mean ± standard error of the mean (SEM). A P value of < 0.05 was considered statistically significant. Statistical significance was determined using a two-tailed Student’s *t*-test between two groups. The organoid single-cell RNA sequencing data were generated in one multiplexed experiment.

## Acknowledgements

Funding: C.C. research is funded by DFG CH2527/2-1, the Novo Nordisk Foundation (NNF22OC0077183 and NNF23OC0086551), and the Carlsberg Foundation (CF23-1319). The authors thank Nanna Søndberg Lindberg Breum Nielsen for her valuable technical assistance and Ina Wagner for support with the microarray experiments.

## Author contributions

C.C. and R.K.G. conceived and supervised the study; N.K., P.G.P., R.K.G. and C.C. designed the experiments, performed the work and analyzed the data; P.N. contributed to western blotting and RT-qPCR experiments. S.M.K., J.B.D., and D.S. contributed to IHC/RNAscope experiments; N.K. and S.M.K. prepared single cells from organoids and multiplexed samples for scRNA-seq; N.K. analyzed human and mouse tissues and prepared tissue sections and libraries for Visium spatial transcriptomics; P.G.P. performed the bioinformatic analyses of the microarray, spatial transcriptomic, and single-cell RNA sequencing data. C.W. and H.-J.M. contributed to the microarray analysis. R.K.G. and C.C. and N.K. contributed to the analytical work and interpretation of the results; M.B. provided human samples; N.K., P.G.P., R.K.G. and C.C. wrote the manuscript.

## Competing interests

The authors declare no competing interests.

## Supplementary Figures

**Supplementary Figure 1.**
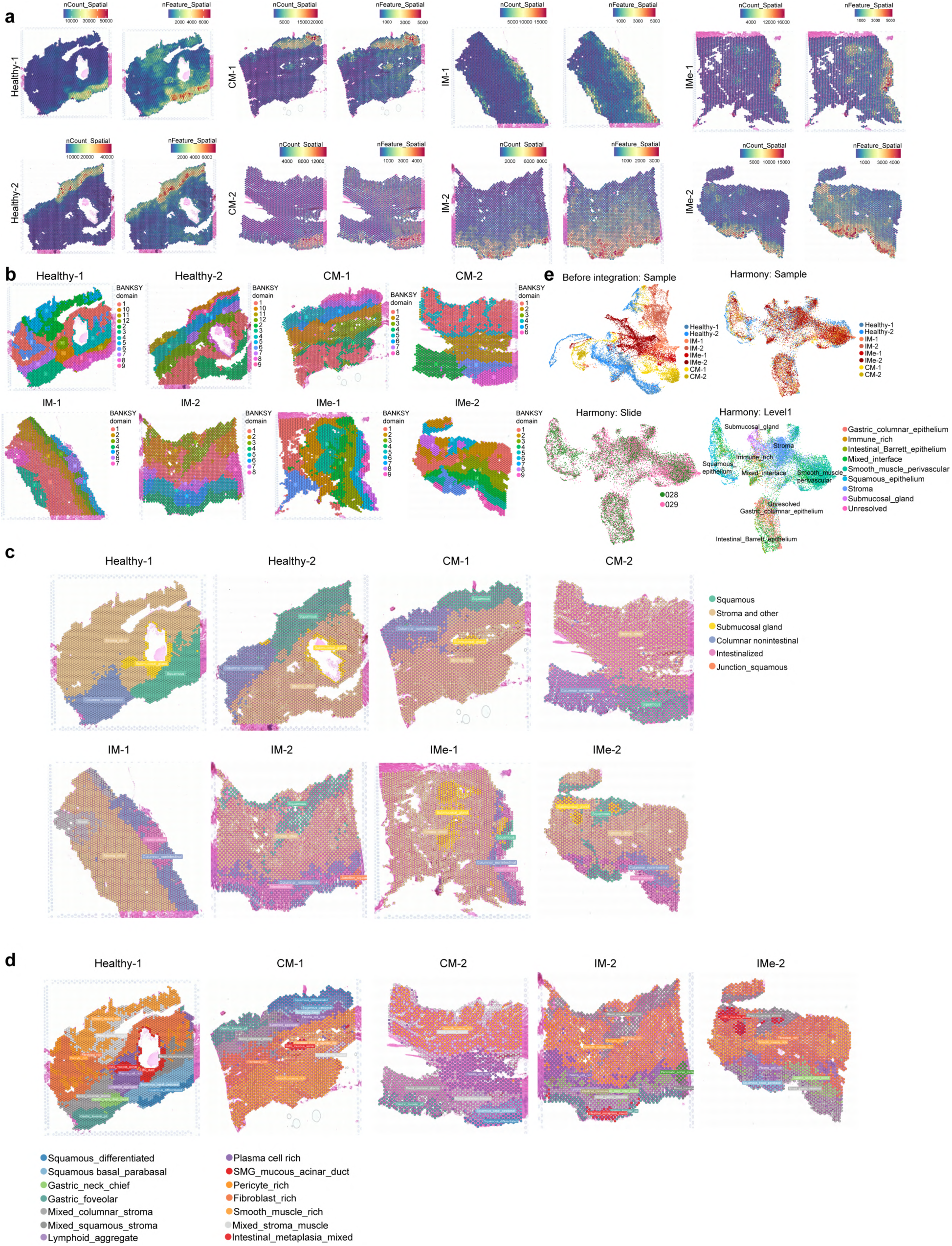
Quality control, spatial-domain analysis, compartment annotation and cross-section integration of the human Visium dataset. **(a)** Spatial maps of post-quality-control total counts (nCount_Spatial) and detected genes (nFeature_Spatial) across all eight sections. **(b)** BANKSY-derived spatial domains for each section, providing a reference-free assessment of local spatial organization. **(c)** Broad spatial compartment annotations across all eight sections, including squamous, junction-transitional, nonintestinal columnar, intestinalized, submucosal gland, and stromal/other regions. **(d)** Representative higher-resolution spatial annotations in healthy, CM, IM, and IMe sections (Healthy-1, CM-1, CM-2, IM-2, and IMe-2). **(e)** Uniform manifold approximation and projection (UMAP) of all spots before integration, colored by section (upper left), and after Harmony integration, colored by section (upper right), slide (lower left), and spot identity (lower right).

**Supplementary Figure 2.**
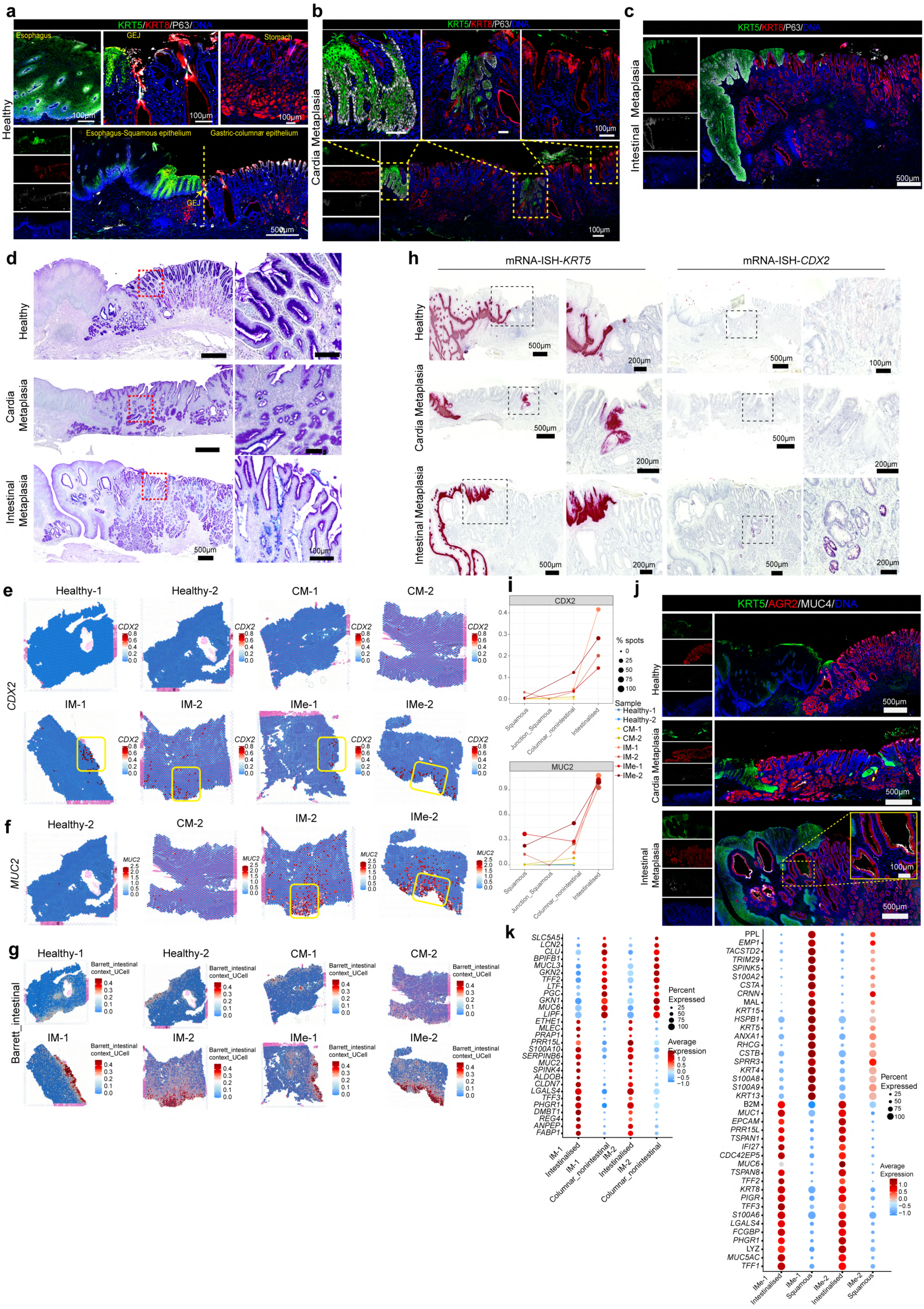
Histological and molecular validation of epithelial-state annotations across healthy and metaplastic human gastroesophageal tissues. (a–c) Representative immunofluorescence images of healthy **(a)**, cardia-metaplastic **(b)**, and intestinal-metaplastic **(c)** human gastroesophageal tissues stained for KRT5 (green), KRT8 (red), p63 (white), and DNA (blue), showing the spatial organization of squamous and columnar compartments at the GEJ. **(d)** Representative Alcian blue–periodic acid–Schiff (PAS) staining of healthy, cardia-metaplastic, and intestinal-metaplastic tissues, showing glandular architecture and mucin-containing regions; boxed areas are enlarged. Goblet cells are identified by Alcian blue staining. **(e,f)** Spatial expression of *CDX2* **(e)** and *MUC2* **(f)** across Visium sections. **(g)** Spatial distribution of the Barrett-associated intestinal-context score calculated with UCell across all eight sections. **(h)** Representative RNAscope images for *KRT5* and *CDX2* in healthy, cardia-metaplastic, and intestinal-metaplastic tissues; boxed areas are enlarged. Red indicates the in-situ hybridization signal. **(i)** Mean expression of *CDX2* (top) and *MUC2* (bottom) across squamous, nonintestinal columnar, and intestinalized compartments in each Visium section. Point size indicates the percentage of spots expressing each gene, and connected points represent regions within the same section. **(j)** Immunostaining of healthy, cardia-metaplastic, and intestinal-metaplastic tissues for KRT5 (green), AGR2 (red), MUC4 (white), and DNA (blue). **(k)** Dot plots of the top concordant differentially expressed genes in intestinalized epithelium relative to nonintestinal columnar epithelium in IM sections from patient B (left), and relative to squamous epithelium in IMe sections from patient C (right). Dot size indicates the percentage of spots expressing each gene; color indicates scaled average expression. Nuclei were counterstained with DAPI in (a-c) and (j). Scale bars are shown in the images. Data in (a-d, h, j) are representative of n= 3 donor tissue samples.

**Supplementary Figure 3.**
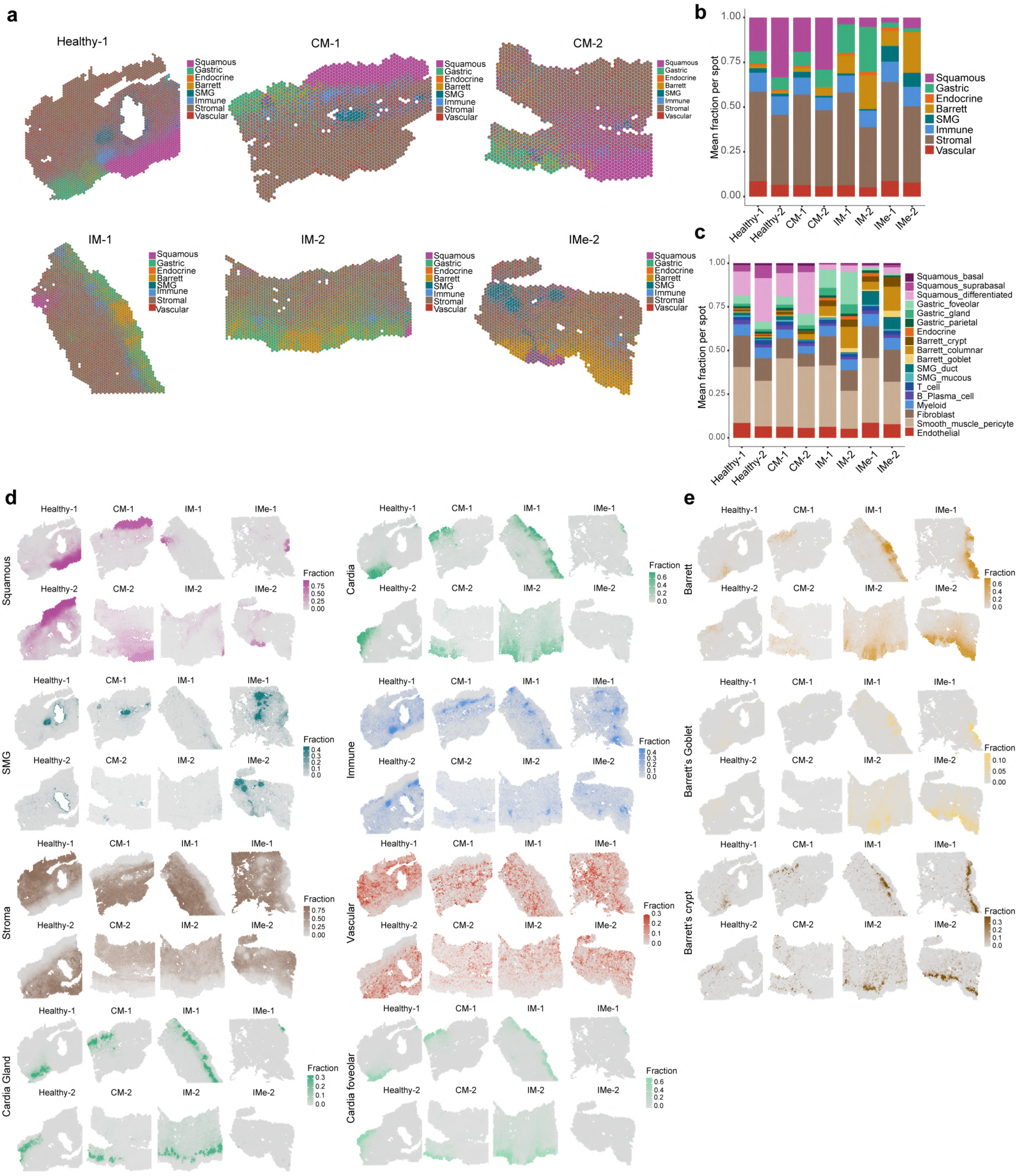
Spatial deconvolution resolves lineage composition across healthy and metaplastic human gastroesophageal tissues. **(a)** Spatial maps of the dominant broad cell lineage per spot in selected sections (Healthy-1, CM-1, CM-2, IM-1, IM-2, and IMe-2), inferred by RCTD using the Nowicki-Osuch et al.^8^ dataset as the reference. **(b)** Mean inferred broad-lineage fractions per spot in each section, including squamous, gastric, endocrine, Barrett-associated, submucosal gland, immune, stromal, and vascular compartments. **(c)** Mean inferred fine cell-type fractions per spot in each section, resolving squamous basal, parabasal, and differentiated populations; gastric foveolar, glandular, and parietal populations; Barrett-associated epithelial states; and stromal, immune, and vascular subtypes. **(d)** (i) Spatial distribution of inferred broad-lineage fractions across all eight sections, shown for squamous, gastric, submucosal gland, immune, stromal, and vascular compartments. (ii) Lower panels show combined gastric-gland and gastric-foveolar fractions across sections. **(e)** Spatial distribution of inferred Barrett-associated epithelial fractions across all eight sections, including total Barrett fraction and selected finer Barrett-associated populations. Color indicates the inferred cell-type fraction per spot.

**Supplementary Figure 4.**
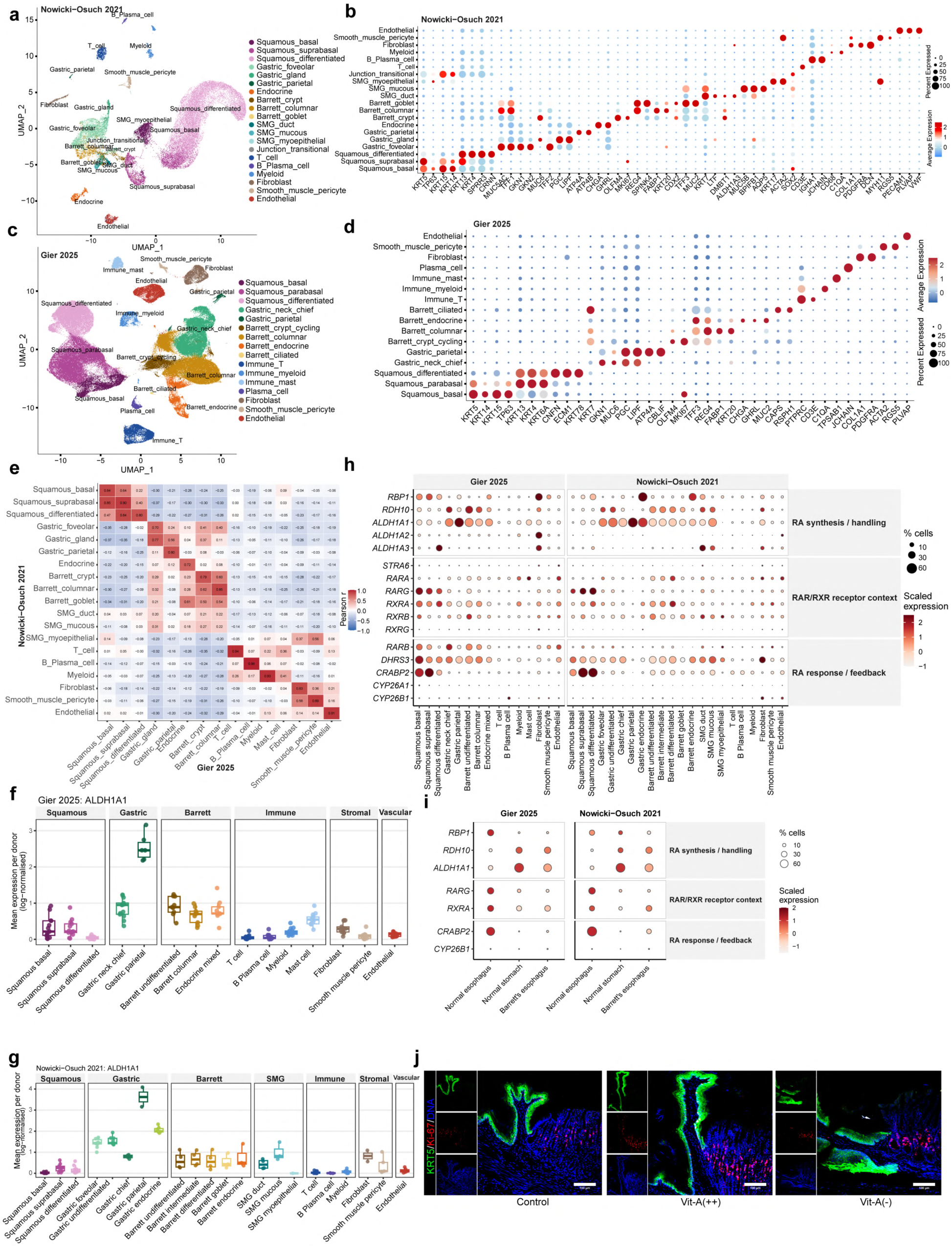
Independent single-cell reference datasets validate cell-type-resolved retinoid expression across the gastroesophageal epithelium. **(a)** Uniform manifold approximation and projection (UMAP) of the Nowicki-Osuch et al.^8^ dataset, used as the primary reference for spatial deconvolution, with cells colored by cell type. **(b)** Dot plot of canonical marker-gene expression across cell types in the Nowicki-Osuch et al. dataset. Dot size indicates the percentage of cells expressing each gene; color indicates scaled average expression. **(c)** UMAP of the external gastroesophageal single-cell reference from Gier et al.^9^, showing epithelial, immune, stromal, and vascular populations. **(d)** Dot plot of canonical marker genes across curated cell types in the independently processed Gier et al. dataset. **(e)** Heatmap of Pearson correlations between harmonized cell-type expression profiles from the Nowicki-Osuch primary reference and the Gier validation reference. **(f, g)** Donor-level *ALDH1A1* expression across epithelial, immune, stromal, and vascular cell types in the Gier (**f**) and Nowicki-Osuch (**g**) datasets. Each point represents the mean log-normalized expression of one donor with at least 20 cells of the indicated cell type; boxes show the median and interquartile range, and whiskers extend to 1.5 times the interquartile range. **(h)** Dot plot of retinoid-pathway gene expression across cell types in both reference datasets, ordered as in Fig. 2a and scaled within each dataset. **(i)** Retinoid-pathway gene expression in epithelial cells from normal esophagus, normal stomach, and Barrett’s esophagus in both datasets. **(j)** Representative immunofluorescence images of the murine squamocolumnar junction from control, high-vitamin-A (Vit-A++), and vitamin-A-deficient (Vit-A-) mice, stained for KRT5 (green), Ki-67 (red), and DNA (blue). Scale bars are shown in the images. Image is representative of n= 3 independent biological mice tissue samples.

**Supplementary Figure 5.**
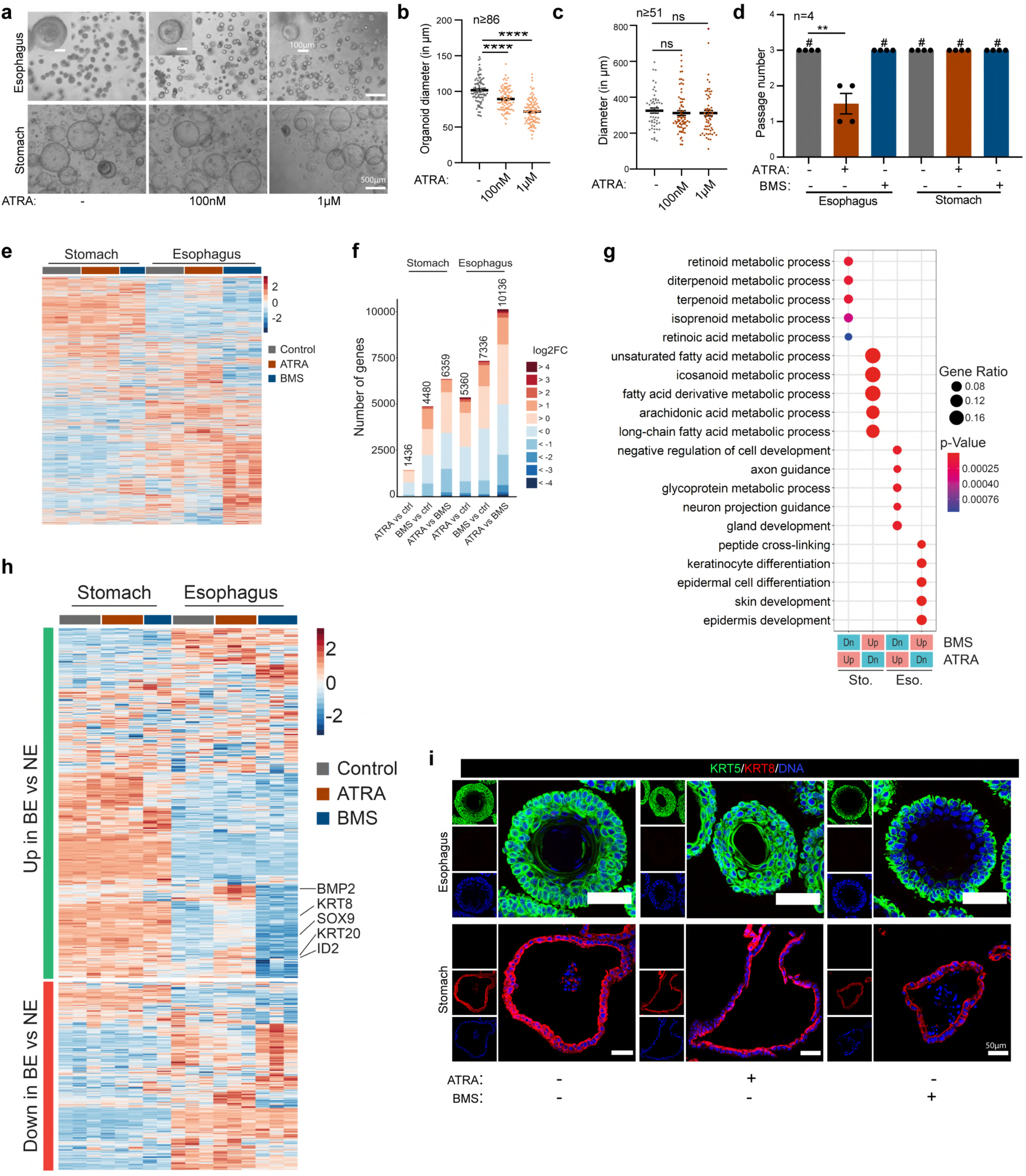
Phenotypic and transcriptomic responses of esophageal and gastric organoids to retinoic acid receptor (RAR) perturbation. **(a)** Bright-field images of esophageal and gastric organoids treated with vehicle or ATRA (100 nM or 1 µM). (**b**, **c)** Quantification of esophageal (**b**) and gastric (**c**) organoid diameter after treatment with the indicated ATRA concentrations. Each point represents one organoid. *n* represents the number of organoids quantified. **(d)** Serial-passage analysis of control-, ATRA-, and BMS493-treated esophageal and gastric organoids. Bars indicate the number of passages achieved; # indicates that organoids could be passaged beyond the number shown. Data represent four independent biological replicates. (e) Heatmap of differentially expressed genes (DEGs) in gastric and esophageal organoids after control, ATRA, or BMS493 treatment. Color indicates row-scaled expression. **(f)** Number of DEGs in the indicated treatment comparisons, grouped by log2 fold-change range. **(g)** Gene Ontology (GO) enrichment analysis of genes up- or downregulated by ATRA and BMS493 in gastric and esophageal organoids. Dot size indicates the gene ratio; color indicates statistical significance. **(h)** Heatmap of human Barrett’s esophagus-versus-normal squamous esophagus signature genes in gastric and esophageal organoids across treatment conditions; selected genes are indicated. Color indicates row-scaled expression. **(i)** Immunostaining of control-, ATRA-, and BMS493-treated esophageal and gastric organoids for KRT5 (green), KRT8 (red), and DNA (blue). Scale bars are shown in the images. Data and images are representative of three independent biological replicates. Data in (b-d) are mean ± SEM; ns, not significant; **P < 0.01; ****P < 0.0001. Source data are provided as a Source Data file.

**Supplementary Figure 6.**
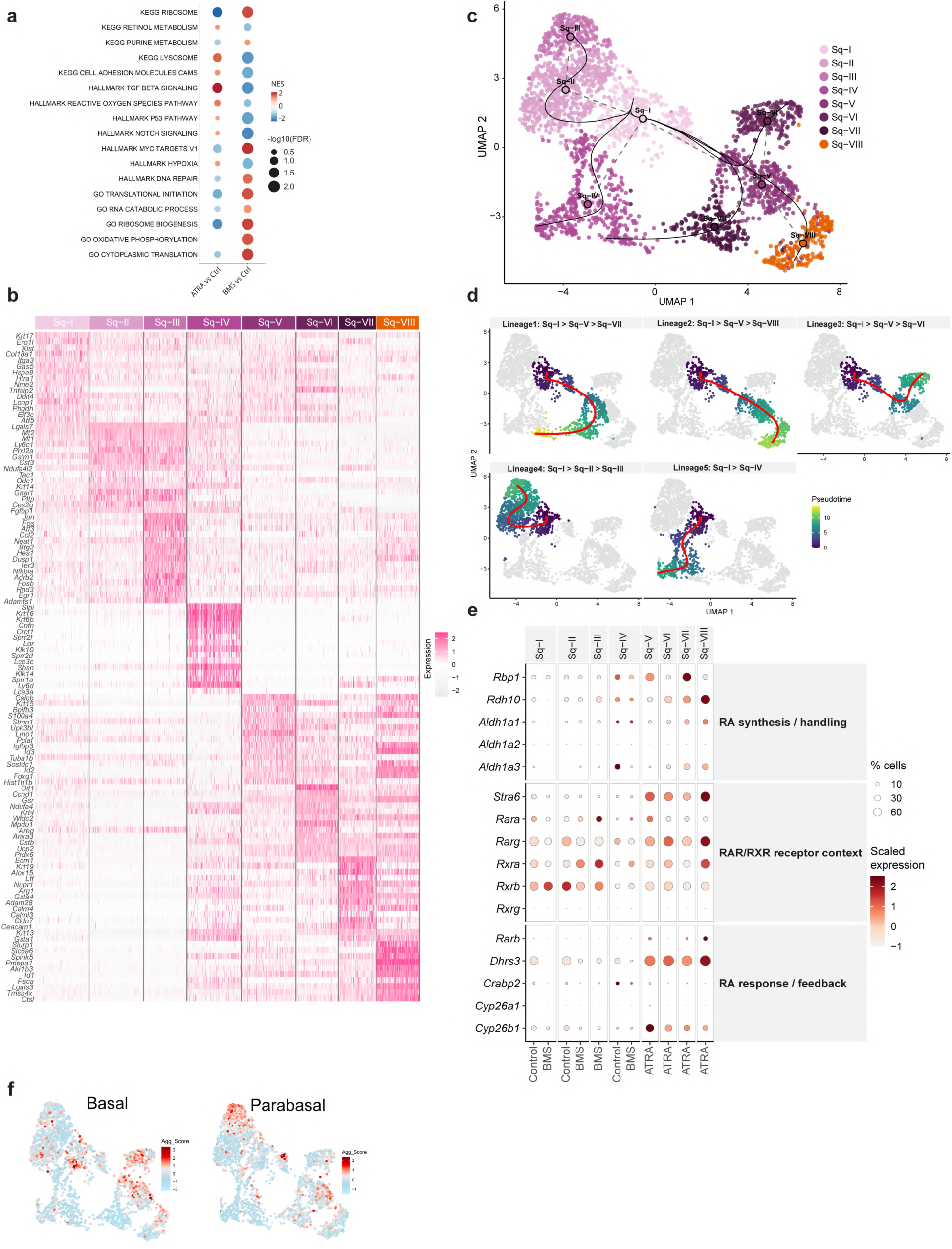
Single-cell characterization of ATRA-responsive esophageal epithelial states. **(a)** Dot plot of gene set enrichment analysis (GSEA) results for KEGG, Hallmark, and Gene Ontology (GO) terms in ATRA- and BMS493-treated esophageal organoids relative to controls. Dot color indicates the normalized enrichment score (NES), and dot size indicates −log₁₀ of the false discovery rate (FDR). **(b)** Heatmap of the top 15 differentially expressed genes (DEGs) for each esophageal epithelial state (Sq-I-Sq-VIII). Columns represent individual cells grouped by state, and rows represent state-associated genes; color indicates scaled expression. **(c-d)** Slingshot-inferred trajectories across esophageal epithelial states, using Sq-I as the starting state; (**c**) Trajectories overlaid on the UMAP embedding; (**d**) Lineage-specific pseudotime values, with cells colored according to their position along each inferred trajectory. **(e)** Dot plot of retinoid-pathway gene expression across esophageal epithelial states and treatment conditions. Dot size indicates the percentage of cells expressing each gene; color indicates scaled average expression. **(f)** UMAP of esophageal organoid cells colored by aggregate basal (*Trp63*, *Timm9*, *Odc1*, *Slc7a1*, *Krt15*, *Krt17*, *Sox2*, and *Col7a1*) and parabasal (*Pcna*, *Top2a*, *Fau*, *Jun*, *Mcm7*, *Ybx1*, *Shmt2*, *Cald1*, and *Tuba1a*) module scores. Source data are provided as a Source Data file.

**Supplementary Figure 7.**
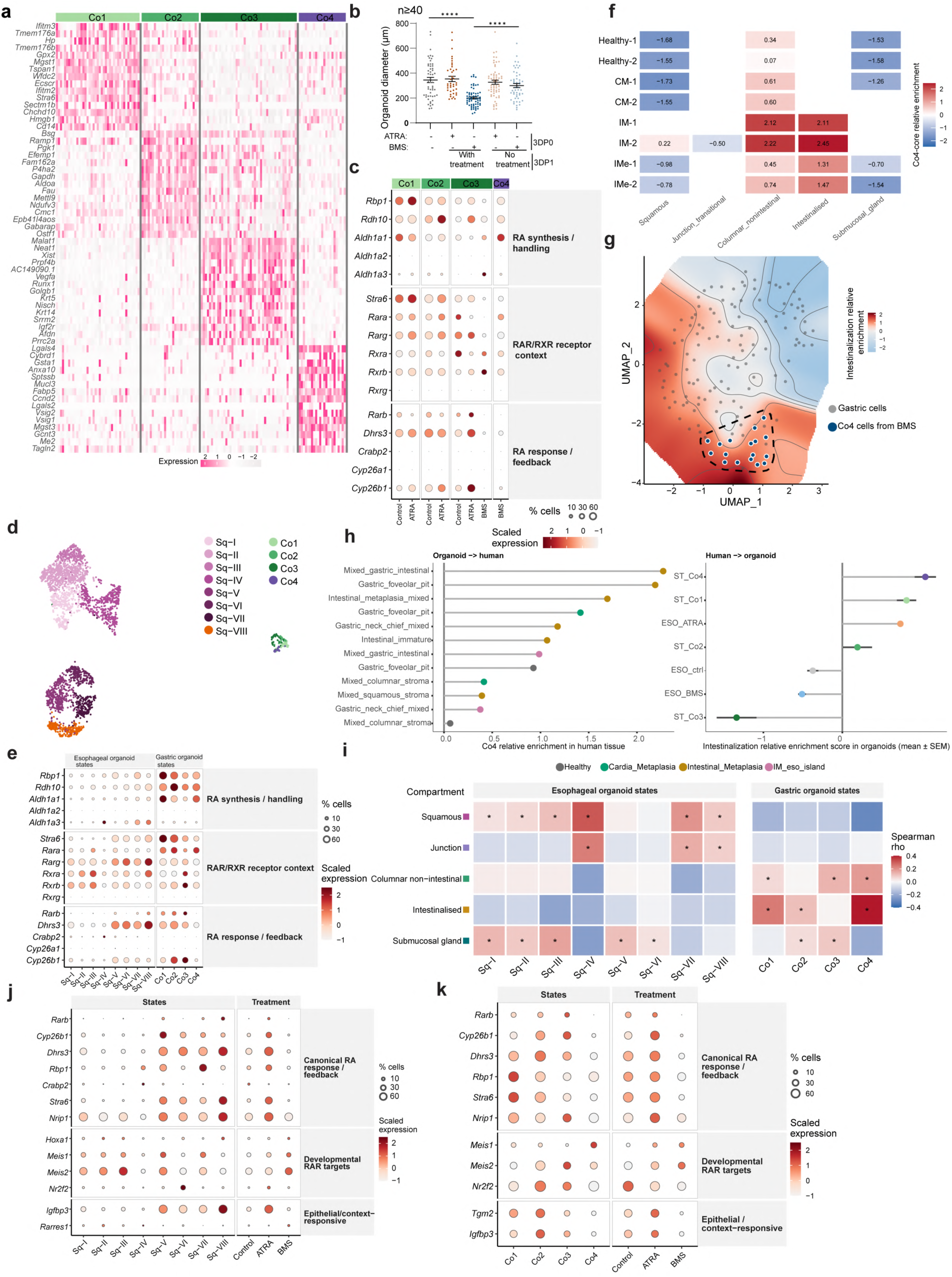
Gastric organoid states, reciprocal cross-species mapping, and retinoic acid–responsive gene programs. **(a)** Heatmap of the top 15 differentially expressed genes for each gastric epithelial state (Co1–Co4). Color indicates row-scaled expression. **(b) S**tomach organoid diameter during continuous treatment (3DP0) and after treatment withdrawal (3DP1). Each point represents one organoid. *n* represents the number of organoids quantified. **(c)** Dot plot of retinoid-pathway gene expression across gastric epithelial states. Treatment-specific columns are shown for states represented by at least 10 cells from the indicated treatment. Dot size indicates the percentage of cells expressing each gene; color indicates scaled average expression. **(d)** Uniform manifold approximation and projection (UMAP) of the joint organoid-cell embedding, colored by epithelial state (Sq, esophageal squamous; Co, gastric columnar). **(e)** Dot plot of retinoid-pathway gene expression across all esophageal and gastric organoid states, scaled jointly across the 12 states in the merged organoid object. Dot size indicates the percentage of cells expressing each gene; color indicates scaled average expression. **(f)** Heatmap showing the relative enrichment of the Co4-core transcriptional program across Visium sections and epithelial compartments. Values represent the difference between standardized UCell scores for genes enriched in Co4 and Co1-Co3; positive values indicate greater similarity to Co4. **(g)** UMAP projection showing the distribution of the human Barrett-associated intestinalization program across gastric organoid cells. Colors indicate the locally smoothed relative enrichment scores, and contour lines delineate regions with similar scores. Blue points and the dashed outline highlight Co4 cells from BMS493-treated organoids; gray points indicate the remaining gastric organoid cells. **(h)** Reciprocal cross-species mapping of mouse organoid and human gastroesophageal epithelial programs; Left, human epithelial states ranked by the Co4 relative enrichment score and colored by tissue condition; Right, organoid populations ranked by the relative enrichment score of the human intestinalization program. Points in the right panel represent mean ± SEM, and n denotes the number of contributing cells. **(i)** Heatmap of Spearman correlation coefficients between mouse organoid epithelial states and human Visium epithelial compartments across 2,354 variable one-to-one mouse-human orthologues. Statistical significance was assessed using a one-sided empirical test based on 1,000 gene-label permutations, followed by Benjamini-Hochberg correction across the correlation matrix; asterisks indicate adjusted P < 0.05. **(j, k)** Dot plots of curated RA/retinoic acid receptor (RAR)-responsive genes across epithelial states and treatment conditions in esophageal (**j**) and gastric (**k**) organoids. Dot size indicates the percentage of cells expressing each gene; color indicates scaled average expression. Data in (b) is mean ± SEM; ****P < 0.0001. Statistical significance was determined using a two-tailed Student’s t-test between two groups. Source data are provided as a Source Data file.

## Notes

### Competing Interest Statement

The authors have declared no competing interest.

